# Metagenome-assembled genomes reveal taxonomic turnover and functional stability in the *Ascophyllum nodosum* microbiome

**DOI:** 10.64898/2026.12.08.772163

**Authors:** Coralie Rousseau, Erwan Corre, Pauline Hamon-Giraud, Gabriel V. Markov, Jeanne Got, Samuel Blanquart, Anne Siegel, Tomás Sauma Sánchez, Luis H. Orellana, Paul Estoup, Sylvie Rousvoal, Philippe Potin, Catherine Leblanc, Simon M. Dittami

**Affiliations:** Integrative Biology of Marine Models (LBI2M, UMR 8227), Station Biologique de Roscoff, Sorbonne University, CNRS, 29680 Roscoff, France; ABIMS, FR2424, Station Biologique de Roscoff, Sorbonne University, CNRS, 29680 Roscoff, France; Univ Rennes, Inria, CNRS, IRISA - UMR 6074, Université Rennes I, Rennes, France; Department of Molecular Ecology, Max Planck Institute for Marine Microbiology, Celsiusstraße 1, 28359 Bremen, Germany

**Keywords:** Brown seaweeds, Holobiont, Functional redundancy, Metabolic cooperation, Seasonal dynamics

## Abstract

The brown alga *Ascophyllum nodosum* and its microbiota together form a dynamic functional entity named holobiont. Microbial partners are thought to influence host morphology and development, and to actively support host health through bioactive compounds, yet their functional potential remains poorly understood. Using deep sequencing of 16 seasonal metagenomic samples, we reconstructed 242 metagenome-assembled genomes (MAGs), including 240 bacterial genomes and two fungal genomes, as well as 55 viral sequences. The dominance of bacterial MAGs likely reflects both an ecological reality and methodological limitations in recovering low-abundance eukaryotic genomes. Despite taxonomic shifts, metabolic functions encoded by the microbial partners remained stable across seasons, suggesting holobiont stability relies on functional redundancy rather than taxonomic persistence. This is illustrated by several key metabolic traits. Several bacterial members are capable of cobalamin biosynthesis, probably a key function for the host. Furthermore, the degradation of complex algal polysaccharides appears to be shared by several *Bacteroidota, Planctomycetota*, and *Verrucomicrobiota*, which have an enriched repertoire of carbohydrate-active enzymes. Together, these findings identify three key partners for future experimental investigations and strongly support the hypothesis that the algal holobiont likely maintains microbial functions rather than microbial species, extending the concept of microbial gardening towards a functional perspective.

**Graphical abstract:** 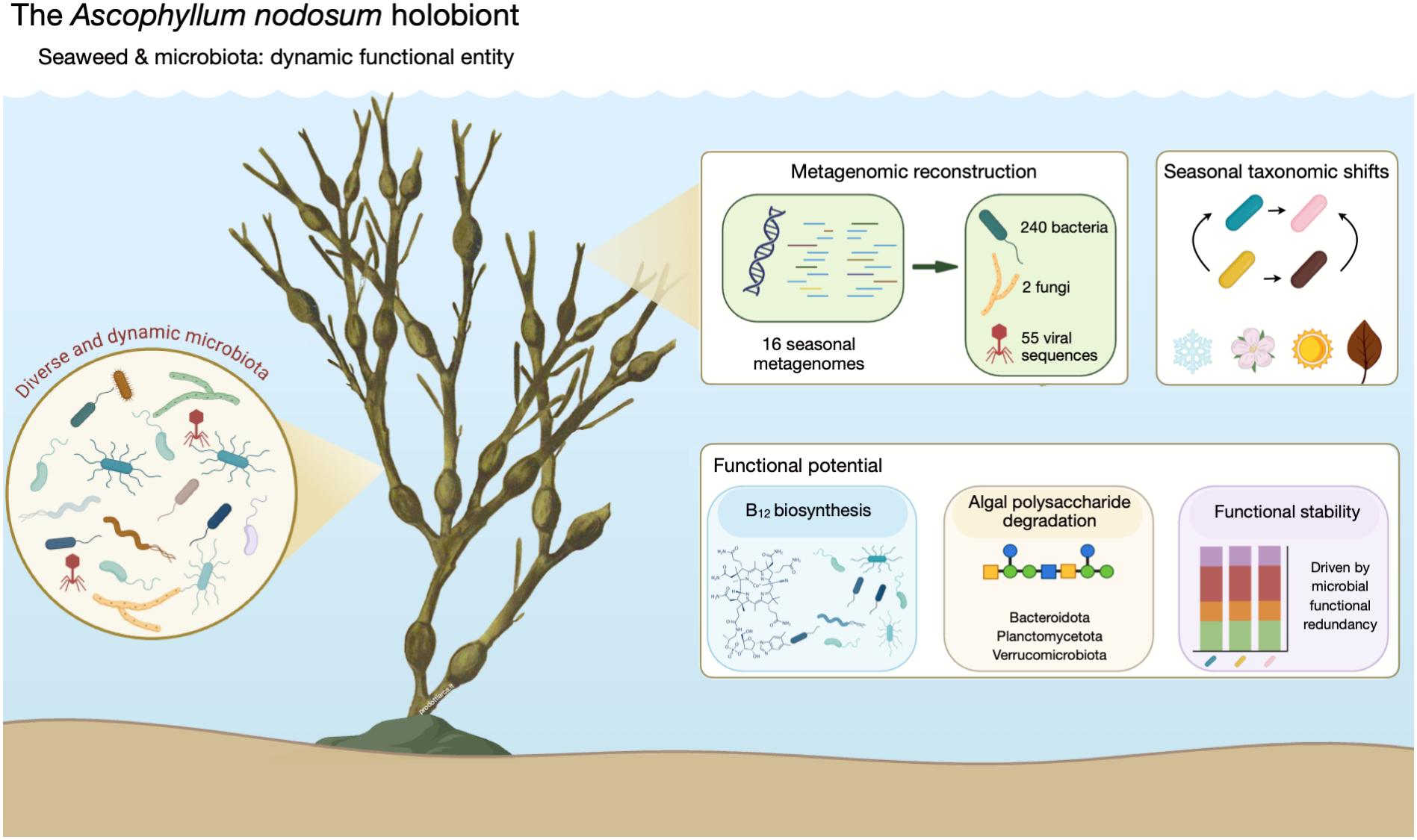

## Introduction

Brown macroalgae are colonized by several macroscopic as well as a wide variety of microscopic organisms, comprising bacteria, eukaryotes, archaea, and viruses (Egan *et al*., 2013). These associations of hosts and microorganisms form a functional entity, sometimes co-dependent, referred to the holobiont (van der Loos et al., 2019; Dittami *et al*., 2021; Saha et al., 2024a; Marzinelli *et al*., 2024a). Many seaweeds depend on their microbial communities, including those within the algal tissues, for growth, normal development, and nutrient supply, as well as for protection from colonization and predation (Wahl *et al*., 2012; Egan *et al*., 2013; Singh and Reddy, 2014). For instance, group B vitamins, are essential cofactors for the functioning of central metabolism (Banerjee and Matthews, 1990; Martens *et al*., 2002), but like other eukaryotes, seaweeds are not able to produce them (Croft *et al*., 2005, 2006). Some symbiotic bacteria are thought to produce and supply vitamin B_12_ (cobalamin) for the seaweed (Weigel *et al*., 2022).

Among brown seaweeds, *Ascophyllum nodosum* is one of the most abundant species along the coasts of the North Atlantic Ocean and represents an excellent model for studying host-microbiome interactions. Previous studies have described a diverse bacterial community both associated with the seaweed surface and inside its tissues (Martin et al., 2015; Brunet et al., 2025; Rousseau et Demoulinger et al., 2025a). As in many other brown seaweeds, the bacterial communities vary across sampling sites, algal tissues, and seasons. In contrast, the fungal community of *A. nodosum* is stable and dominated by two fungi *Mycophycias ascophylli* (formerly *Mycosphaerella ascophylli*), and *Moheitospora sp*. (formerly *Juncigena* sp., Rousseau et al., 2025c). Yet this taxonomic picture says little about function and the metabolic exchanges between this community and the host are largely unexplored. Genome-resolved metagenomics, which reconstructs metagenome-assembled genomes (MAGs) of both cultivable and uncultured microorganisms, provides an opportunity to generate new insights into the functional capacities of microbial taxa (Weigel et al., 2022; Zhang et al., 2024; van der Loos et al., 2025).

Although the taxonomic composition of the *A. nodosum* microbiome has been increasingly documented, it remains unclear whether the pronounced seasonal turnover of microbial taxa results in shifts in metabolic functions. To address this, we reconstructed 242 metagenome-assembled genomes from 16 samples along a one-year survey to i) generate a genomic resource capturing bacterial, archaeal, eukaryotic and viral diversity across the year ii) determine how seasonal changes in microbial community composition influence the functional potential of the holobiont, and iii) link the putative ecological roles of different partners with their genomic properties and metabolic capabilities.

## Experimental Procedures

### 1. Sample collection and DNA extraction

A seasonal survey was carried out at Pleubian (Brittany, France) on January 25th, April 26th, July 18th, and September 7th in 2022. To characterize the associated microbial community, four entire *Ascophyllum nodosum* were chosen randomly, placed in UV-sterilized plastic bags, and kept on ice during sampling. Once at the laboratory, samples were frozen and stored at -80°C. The 16 individual samples were manually pre-ground in a large mortar containing liquid nitrogen to keep them frozen. Samples were then manually ground more finely with sterilized sand. The mortar was carefully cleaned with 70% ethanol between each individual to avoid microbial contaminations. The DNA extraction of each sample was performed in triplicate to increase DNA concentration. The protocol was based on CTAB extraction buffer and chloroform/isoamyl separation, and the extracted DNA was purified twice with NucleoSpin Plant II kit (MachereyNagel, Germany) and with AMPure XP beads (Beckman Coulter, Brea, CA, USA). The DNA extraction protocol was detailed in Method section 2 in (Rousseau et al., 2025a, 2025b).

### 2. Illumina library preparations and sequencing

Library preparation was performed according to the Illumina DNA Prep Reference Guide (Document #10000000254 16 v10) with the Illumina DNA Prep (M) Tagmentation 96 samples kit (Ref. 20018705) and the IDT for Illumina DNA/RNA UD Index Set C 96 indexes (Ref. 20043019) at the Genomer facility (Roscoff, France). The DNA concentration was first normalized with molecular biology grade water (ref. 46-000-CV, Corning, USA) to obtain 350 ng of DNA, except for sample JAN_I5, where only 160 ng of DNA were obtained, as the initial DNA concentration was too low (5.20 ng/μL). We chose to keep small PCR amplicons by adding 81 μL of IPB during the clean-up library step. Libraries were quantified with the Qubit® dsDNA Broad Range Assay Kit (Thermo Fisher, USA), normalized at 20 nM, and pooled. Library quality and quantity were analyzed with Agilent High Sensitivity DNA Analysis kit on the BioAnalyzer Agilent (Agilent Technologies, Inc, USA). NovaSeq 6000 S4 sequencing was performed at the Genomics Core Facility GenoA platform (Nantes, France) (protocol ref. #1000000019358v11 Material #20023471) using a NovaSeq 6000 SP S4 Reagent Kit 300 cycles v.1.5 (ref. 20028312).

### 3. Illumina assembly

The quality of the demultiplexed metagenomics raw reads was visualized using FastQC v.11.9 (https://www.bioinformatics.babraham.ac.uk/projects/fastqc/) and cleaned by removing Illumina’s adaptors and low-quality reads (<Q15) using fastp v.0.23.1 (Chen, 2023). Reads corresponding to *Ascophyllum*, identified with the genome available from the Phaeoexplorer project (Denoeud et al., 2024), were removed with bowtie2 v.2.5.1 (Langmead and Salzberg, 2012) and samtools v.1.18 (options -f 12, -F 256) (https://www.htslib.org/). The average coverage for each metagenome was estimated using Nonpareil v.3.5.5 (Rodriguez-R et al., 2018), to assess whether the sequencing effort was sufficient to representatively capture the diversity of the microbial communities. The 16 metagenomes were co-assembled with Megahit v.1.2.9 (Li et al., 2015) with the preset meta-large and a minimum contig length of 1000, although metaSPADES v.3.15.5 was also tested for comparisons (kmer sizes: -k 21,33,55,77,99,127). All the operations were performed on the ABIMS cluster of Station Biologique de Roscoff (France).

### 4. Obtain prokaryotic metagenomes-assembled genomes

The following steps were carried out using the Snakemake workflow (Mölder et al., 2021) available with anvi’o v.8 (Eren et al., 2021) on the DATARMOR cluster of Ifremer (Plouzané, France). To generate an anvi’o contigs database of the co-assembly, the “anvi-get-contigs-database” program was run. It computes k-mer frequencies for each contig, soft-splits contigs longer than 20,000 bp into smaller ones, and identifies Open Reading Frames (ORFs) in the contigs with Prodigal (Hyatt et al., 2010). The functional annotation was obtained by using “anvi-run-ncbi-cogs” with the COG20 database (Galperin et al., 2021) and the identification of Hidden Markov Models (HMMs) was performed by running the “anvi-run-hmms” program against the default HMM sources of anvi’o (Bacteria_71, Archaea_76 and Protista_83) to access genome completeness and redundancy.

Read recruitments were carried out by mapping the short reads on the resulting contigs with the “all against all” flag using bowtie2 and samtools, generating BAM files for the 16 metagenomic samples. To compute the coverage per nucleotide position and statistics obtained on the BAM files, the “anvi-profile” program was used. Then, we used “anvi-merge” program to merge the 16 resulting anvi’o profiles. An automatic binning, with a maximum of 100 clusters to prevent artificial splitting of bins, was performed with CONCOCT v.1.1.0 (Alneberg et al., 2014). All bins were refined manually using “anvi-refine” program on the anvi’o interactive interface. The Metagenome-Assembled Genomes (MAGs) were dereplicated using “anvi-dereplicate” program based on fastANI with a similarity threshold of 0.95. All MAG qualities were estimated using the lineage workflow of CheckM v.1.2.2 (Parks et al., 2015) and filtered based on a minimum the quality threshold. For each MAG, a quality score was calculated by subtracting five times the contamination percentage from the completion percentage, and only MAGs with a score greater than 50 were kept ([completion%] - 5*[contamination%] ≥ 50) (Orellana et al., 2023; Gurbich et al., 2023). These selected MAGs were once again run through the mapping steps to obtain final coverage. The “anvi-summarize” program was run to obtain sequence and abundance information for each MAG. The relative read abundance was defined as the mean coverage of the contigs divided by the overall mean coverage of the sample. Taxonomic assignment of the MAGs that passed the quality filtration was performed using GTDB-tk *classify_wf* workflow v.2.4.1 (Chaumeil et al., 2022) with the GTDB database. We used the marker protein sequence alignment generated by the GTDB-tk align command, after masking positions with over 0.5 gap frequency, to reconstruct a maximum likelihood tree in IQTREE v.3.0.1 (Minh et al., 2020) using the WAG model with 1000 ultrafast bootstrap replicates.

### 5. Searching eukaryotic MAGs

As the anvi’o pipeline was initially designed for bacteria, eukaryotic contigs were not assigned. To identify the *Mycophycias ascophylli* MAG(s), all split sequences (i.e. the contigs split into 20kb fragments by anvi’o) were exported from the contig database with the “anvi-export-contigs” program. All protein sequences (27,835 sequences, as of March 22nd, 2024) of the closest fungus to *M. ascophylli* available in the NCBI non-redundant database, *Cercospora kikuchii* (taxonomy ID 84275) were then aligned against these sequences with tblastn v.2.15.0 (options: -*evalue 1e-20, -num_alignments 1*). The contigs that matched were implemented in the profile database with the “anvi-import-misc-data” program. This added one additional concentric circle in the “anvi-interactive” interface, highlighting contigs with significant similarity with C. kikuchi, which therefore are likely to correspond to *M. ascophylli*. The same method was used to find *Moheitospora sp*. contigs with the *Moheitospora sp*. genome (Rousseau et al., *in prep*; Rousseau, 2025).

In addition, 8 unclassified MAGs with lengths over 9Mb with no completion (meaning no bacterial HMMs, except for one with 64% of completion and 8.4% of redundancy with a length of 14 Mb) were checked using the HMM of Busco v.5.5.0 with the Eukaryota_odb10 databases (Manni et al., 2021). The Busco analysis revealed no matches with conserved eukaryote genes in these MAGs.

### 6. Identification of viral MAGs

To explore the viral community, two complementary approaches were used. Viral contigs from the assembly were searched using VirSorter2 v.2.2.4 (Guo et al., 2021). In parallel, sequences were screened using Hidden Markov Models (HMMs) targeting conserved viral hallmark proteins. HMM profiles were retrieved from the Virus Orthologous Groups Databases v.233 (VOGDB) and included key markers such as the major capsid protein (MCP), the DNA polymerase, the terminase enzyme, the portal protein, tail-related proteins, and the RNA-dependent RNA polymerase (RdRp). The MCP is a key structural component that forms viral capsids while the DNA polymerase is involved in viral genome replication, both highly conserved among many DNA viruses. The terminase enzyme and portal protein are key components of the viral DNA packaging machinery during phage assembly, and the tail-associated proteins are a structural component of tailed bacteriophages. Finally, the RdRp is one of the universal gene markers shared by RNA viruses (Payne, 2022). The viral sequences in the metagenomic assembly were screened with the “anvi-run-hmm” against these HMM collections. We merged identified viral sequences for both methods, and we assessed their qualities with checkV v.0.8.1 (Nayfach et al., 2021). We kept only viral sequences qualified by checkV as complete, high and medium quality. Taxonomic identifications of these viral sequences were assigned using geNomad v.1.11.1. We removed the positive control (PhiX) introduced during sequencing and detected during the viral taxonomic assignment. The depth of coverage of each viral MAG across samples was accessed using bowtie2 v.2.5.4, samtools v.1.21, and coverM v.0.7.0 with the mean method.

### 7. Metabolism estimation of all MAGs

The KEGG database v117.0 was downloaded with the “anvi-setup-kegg-data” program and all contigs were annotated with the “anvi-run-kegg-kofams” program. The metabolism of each MAG was estimated with the “anvi-estimate-metabolism” program from KEGG annotations with the --add-coverage option to obtain coverage of each module from samples. We searched modules and MAGs enriched across seasons by starting with a Shapiro normality test, followed by ANOVA tests based on the coverage of each MAG and module if the distribution was normal, or Kruskal-Wallis tests if not. These analyses were carried out with stats R package v.4.3.3. P-values were adjusted for multiple comparisons using False Discovery Rate (FDR) method, available in the function p.adjust of the stat R package.

CAZyme and peptidase annotations (v.14 and release 2023.02.22, respectively) were obtained using dbCAN2 implemented in the METABOLIC tool v.4.0 (Zhou et al., 2022). Community structures based on CAZyme and peptidase annotations were estimated using the Bray–Curtis dissimilarity index with non-metric multidimensional scaling (nMDS) ordinations and statistical analyses were based on a PERMANOVA test with 999 permutations (R v.4.5.2, vegan v.2.7-2).

### 8. Linking metabarcoding and metagenomics collections for a metabolic complementarity analysis on potential key microbes

Our previous paper provided an exhaustive view of the bacterial and fungal diversity of the *Ascophyllum nodosum* microbiome using metabarcoding analysis (Rousseau et al., 2025c), highlighting key ASVs (Amplicon Sequence Variants) potentially involved in holobiont stability. To associate ASVs with MAGs, we firstly searched taxonomic correspondences at the genus level between the SILVA/PR2 and GTDB databases, which were respectively used for the metabarcoding and metagenomics data taxonomic assignments. Taxonomic assignments were then manually curated to resolve any discrepancies between databases. In parallel, we assessed the concordance of relative abundance patterns between ASVs and MAGs using Spearman correlation, which provided a confidence score for each correlation. Only correlations with a correlation coefficient greater than 0.5 were retained. When multiple ASVs were associated with a single MAG, only the ASV showing the highest correlation coefficient was kept.

Gene annotation was performed on this MAG collection using prokka v.1.14.6 for bacteria (Seemann, 2014) and funannotate v.1.8.15 for fungi (Palmer and Stajich, 2020). Genome-scale metabolic networks for each MAG were reconstructed using the recon function of the metag2metabo tool v.1.6.1 (Belcour et al., 2020), using --clean and --noorphan as options. The genome-scale metabolic network (GSMN) of *Ascophyllum nodosum* was obtained starting with a draft from the Phaeoexplorer project that was iteratively gapfilled using additional curation steps (Hamon-Giraud et al., 2025). To identify compounds specifically produced through metabolic complementarity, we used the HoloInteract tool with the -m full option and seawater as seed (accessed on February 10, 2026, https://github.com/AuReMe/HoloInteract, Hamon-Giraud et al., 2025). GSMN of *A. nodosum* and the seawater seed are available on Zenodo (10.5281/zenodo.24326067). HoloInteract was designed to analyze all possible pairings of microorganisms on one side, and hosts on the other side. In order to calculate complementarities also between any two microorganisms, we entered the whole set of metabolic networks both as host and as symbiont networks. Only non-redundant MAG pairs were considered (e.g., B vs. A, if A vs. B is already there) for further analyses. Statistical differences were assessed using Wilcoxon tests from the stats R package v.4.5.2.

## Results

### 1. Dominance of bacterial metagenome-assembled genomes

The 16 metagenomic samples from Illumina sequencing yielded a total of 20,491,807,534 reads, including an average of 83.4% of reads belonging to the host *Ascophyllum nodosum*. After excluding host-derived reads, our sequencing effort capture between 66 and 79% of the microbial diversity (Supplementary figure 1). The co-assembly resulted in 1,994,319 contigs with an N50 value of 2,633 bp (Supplementary Table 1). A total of 2,600 bins were generated, including many contaminated (redundancy > 10%) and incomplete bins. After manually curating eukaryotic and prokaryotic bins, a final set of 242 non-redundant MAGs, characterized by a completion rate exceeding 50% and redundancy below 10%, was used for further analysis. The collection of MAGs comprised 80 MAGs with > 90% completeness, 119 MAGs with completeness between 90% and >70%, and 43 MAGs with completeness between 70% and 50% (Supplementary table 2).

Bacteria accounted for most of the dataset with 240 out of the 242 MAGs and 74% of all gene calls predicted from the co-assembly (Supplementary figure 2). The phylum *Pseudomonadota* represented the largest proportion of the bacterial dataset (120 MAGs), followed by *Planctomycetota* (46 MAGs), *Bacteroidota* (38 MAGs), *Verrucomicrobiota* (15 MAGs), *Bdellovibrionota* (10 MAGs), *Cyanobacteriota* (6 MAGs), *Myxococcota* (4 MAGs) and *Actinomycetota* (1 MAG) (Figure 1). Additionally, 3.3% of all gene calls were assigned to eukaryotes, among which two MAGs were identified as fungi: *Mycophycias ascophylli* (completion 93.7%, redundancy 0%) and *Moheitospora sp*. (completion 89%, redundancy 0.4%) (Supplementary Table 2). A total of 3.3% of all gene calls were assigned to eukaryotes. MAG length and GC content varied across phyla (Figure 1A and B). The two fungi, both belonging to the phylum *Ascomycota*, corresponded to the largest MAGs (21.8 Mb for *Moheitospora sp*. and 17.6 Mb for *M. ascophylli*). In comparison, bacterial MAGs were significantly smaller (ANOVA test p-value < 2.10^-16^) with average sizes per phylum ranging from 2.8 Mb in the *Bdellovibrionota* to 4.5 Mb in the *Planctomycetota* (Figure 1A).

**Figure 1:**
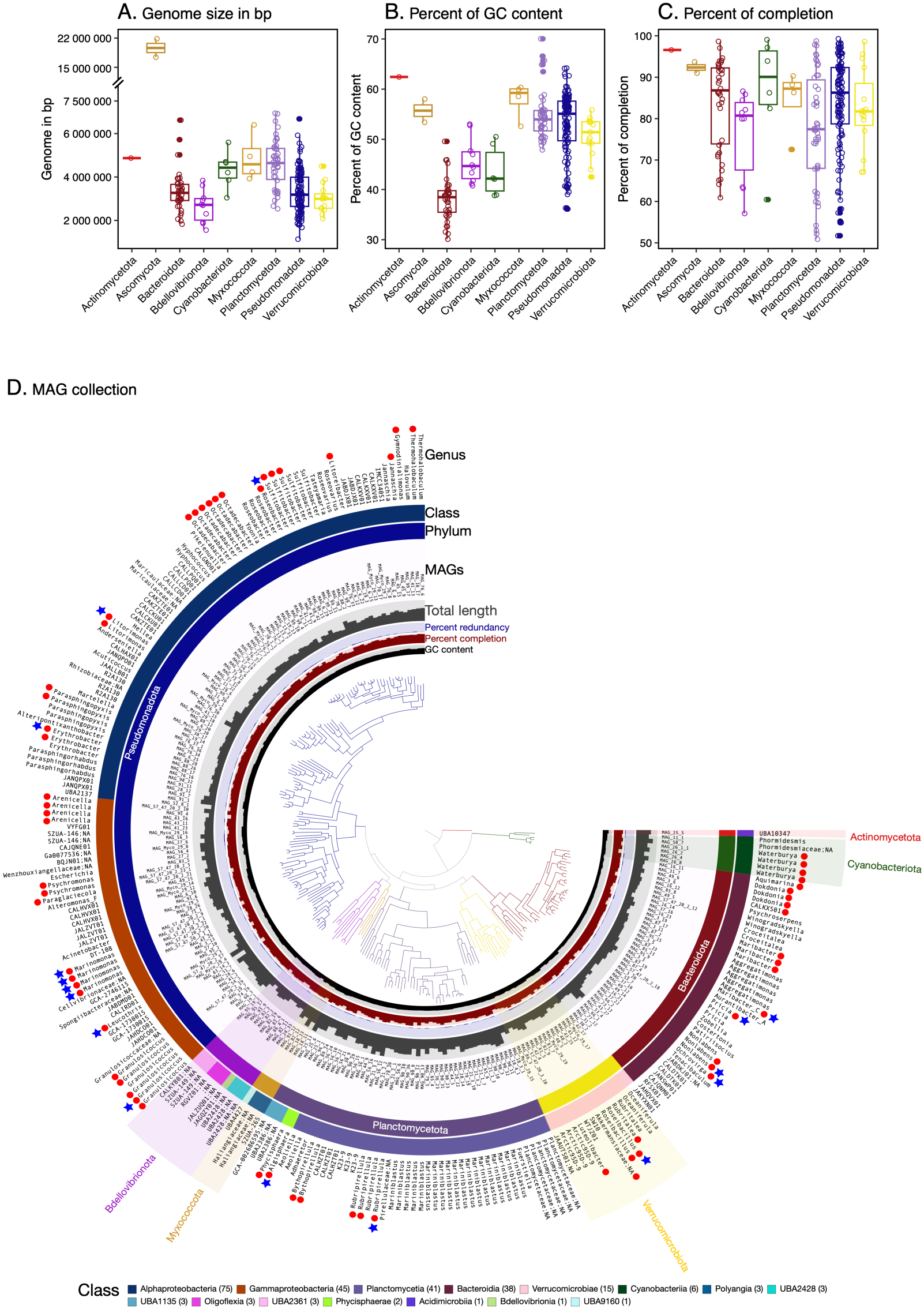
Fungal and bacterial MAGs associated with the brown seaweed *Ascophyllum nodosum*. Boxplots in panels A-C show the different characteristics of MAGs across phyla. The phylogenetic tree in panel D illustrates the diversity only for the bacterial MAG collection. Color indicates phyla and classes. The tree is rooted with the *Actinomycetota* MAG. The minimum and maximum values for completeness, redundancy and GC content range from 0 and 100%, while the maximum genome length is 7Mb. Red dots and blue stars correspond respectively to MAGs shared with the metabarcoding dataset and identified as key-hubs (Rousseau *et al*., 2025c). NA means non-assigned.

A total of 72,113 viral contigs (0.15% of all gene calls) were found in the metagenomics dataset, including 67,224 contigs identified by VirSorter and 12,001 contigs by the HMM method. Only 4,889 contigs were shared between the two analyses. We based our analysis on 55 viral sequences that met the quality thresholds for complete (14 viral sequences), high-quality (14 viral sequences), and medium-quality (27 viral sequences) by CheckV (Supplementary table 3). Most of these viral sequences are assigned to the class *Caudoviricetes* (35 sequences), 2 were classified as *Faserviricetes*, and 1 as *Arfiviricetes*, while 17 were unclassified.

### 2. Some bacterial MAGs exhibit distinct seasonal patterns

A four-month time series was analyzed to investigate seasonal variations in microbial abundances. Among the 242 MAGs, relative read abundance was highest in MAG_91_1: here read coverage across all samples was 221 times higher than in the average MAG (Supplementary tables 2 and 4). This MAG was assigned to the family *Geminicoccaceae* and the genus JANQPX01 from the GTDB database. It had 85% completeness, 4% contamination, and a genome length of 4.7Mb. The second most abundant MAG in terms of read coverage was MAG_3_6, assigned to the *Dokdonia* genus, with a coverage of 184 times the average coverage across all samples. The fungus *Mycophycias ascophylli* was the third most abundant with a relative read abundance of 169.

Statistical tests were used to determine whether specific MAGs showed significant associations with seasons (Figure 2). Overall, 36 bacterial MAGs exhibited a significant seasonal signal. Among these, MAG_91_1 (*Geminicoccaceae*), the most abundant MAG overall, reached its highest abundance in January and declined in April, July, and September. MAGs belonging to the *Planctomycetia* class were mostly predominant in January. In contrast, MAG_88_28 and MAG_88_26, assigned to *Alteripontixanthobacter* and *Erythrobacter*, respectively, were enriched in July and September. Dokdonia (MAG_31_7) and *Waterburya* (MAG_28_8 and MAG_26_4) were observed in September. The same test was applied on the viral sequences to detect any seasonal pattern, but no significant associations with season were detected (Supplementary figure 3 and Supplementary table 5).

**Figure 2:**
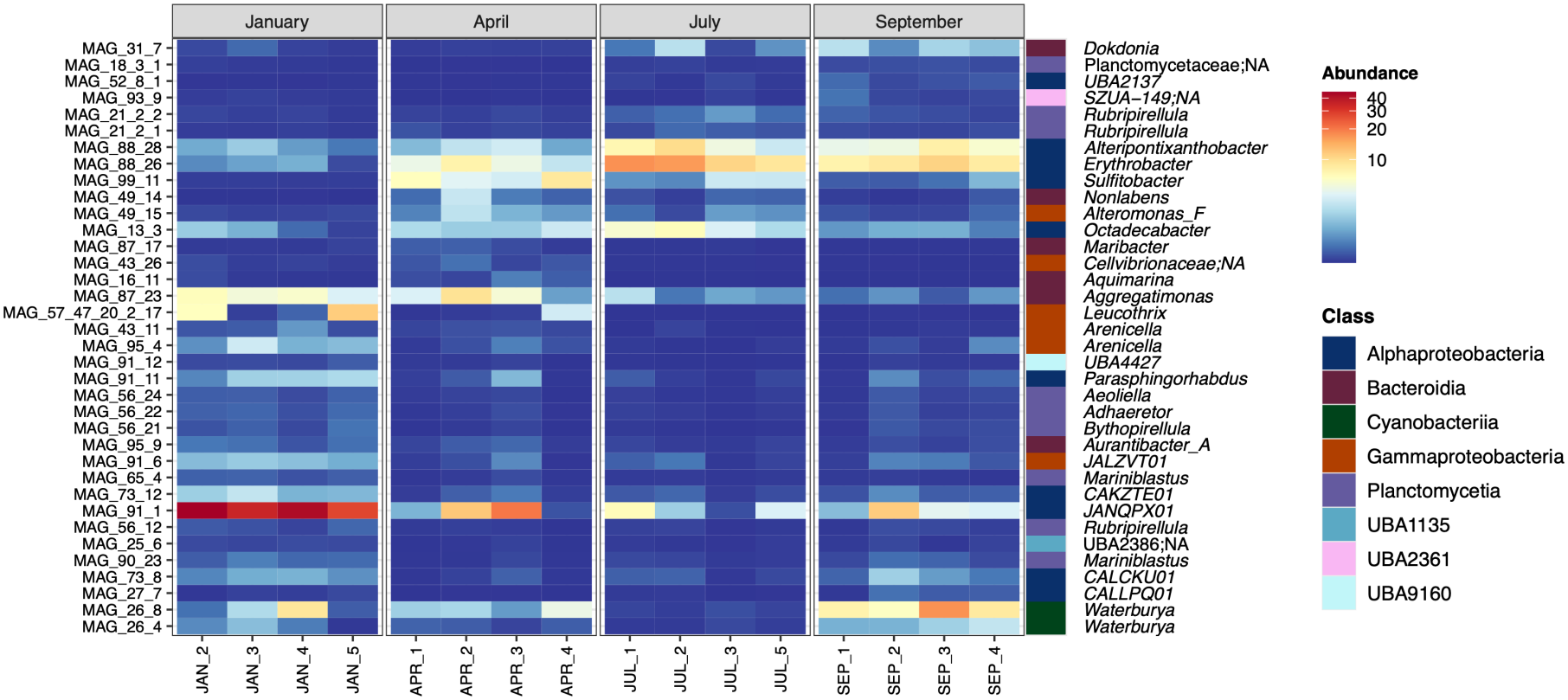
Abundance variation of the specific MAGs across the 16 samples. The heatmap shows only MAGs with an adjusted p-value < 0.05 (ANOVA and Kruskal-Wallis tests, see method section 7). The stronger the red, the more abundant is the MAG. Spearman correlation was used to assess the relationship between MAG abundance patterns and sampling order. UBA1135, UBA2361 and UBA9160 are belonged to the Planctomycetota, Bdellovibrionota and Myxococcota phyla, respectively.

### 3. KEGG modules reveal a metabolic redundancy

A clear metabolic stability is observed across the 16 samples (Figure 3). To identify potential functional shifts, a statistical analysis was applied to the 364 detected KEGG modules to determine which exhibited significant differences in coverage across sampling times. Limiting the false discovery rate (FDR) to 5%, i.e., an adjusted p-value < 0.05, only one module was found to vary significantly across sampling times: NAD(P)H:quinone oxidoreductase, chloroplasts and cyanobacteria (M00145, adjusted p-value=0.02). Even under a highly permissive adjusted p-value threshold of 0.20, only 19 modules were found to vary across the sampling period (Supplementary figure 4), indicating that only a few modules were close to the significance threshold.

**Figure 3:**
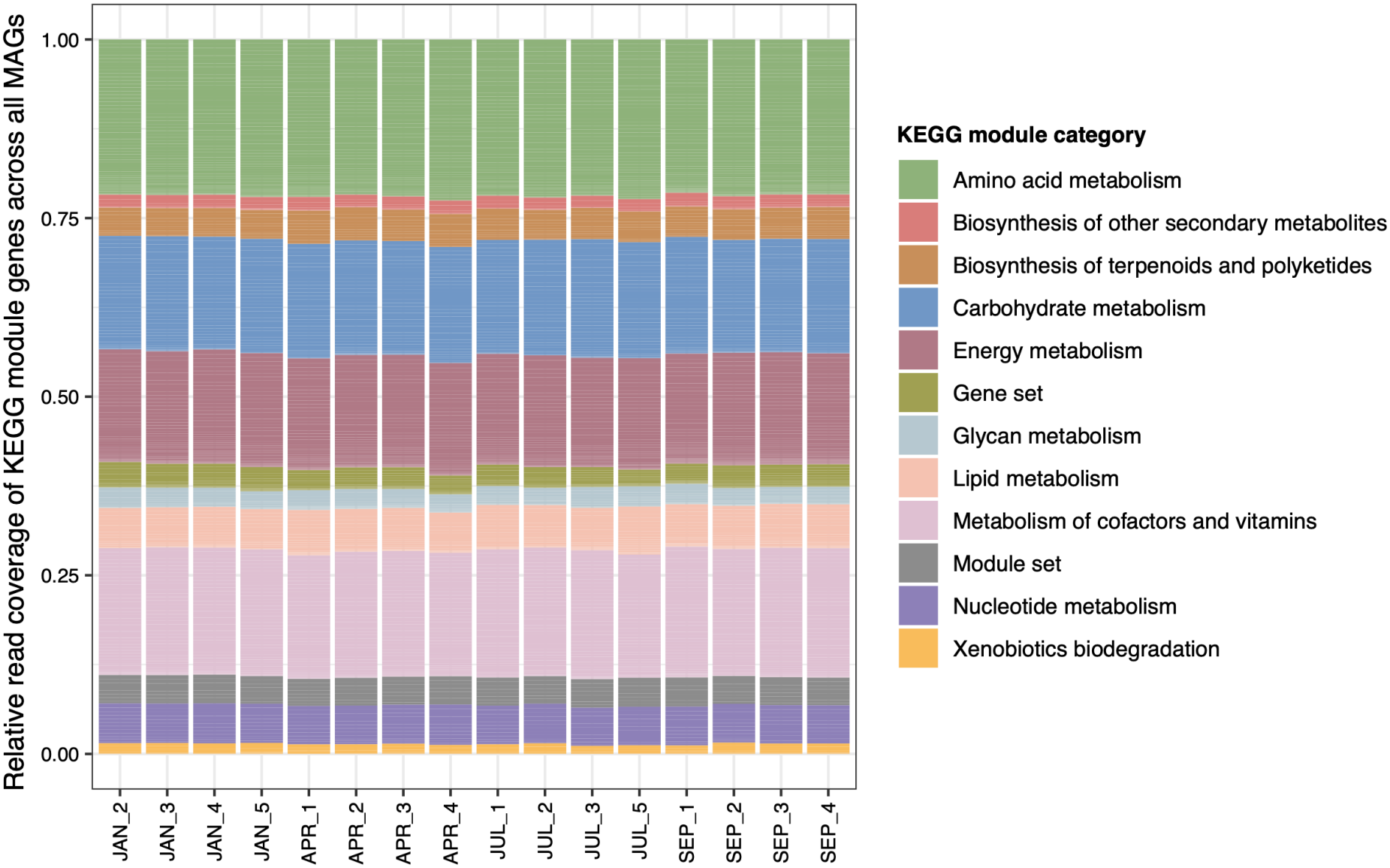
Prediction of microbial metabolic functions across *Ascophyllum nodosum* samples. Values reflect the relative abundance of KEGG module genes covered by reads across all MAG. Colors represent KEGG module categories, including standard metabolic pathways (e.g., amino acid metabolism, energy metabolism) as well as two non-metabolic categories: Gene set (collections of genes defining organism-specific or phenotypic signatures) and Module set (curated sets of KEGG modules used to characterize functional profiles of microbial genomes). JAN=January, APR=April, JUL=July, SEP=September

Among all MAGs, 57 bacterial MAGs were predicted to encode vitamin B_12_ biosynthesis pathways (i.e., adenosylcobalamin) (Figure 4). Most of these MAGs belonged to the *Alphaproteobacteria*, predominantly within the family *Rhodobacteraceae*, followed by *Gammaproteobacteria* (33 and 17 MAGs, respectively). The remaining MAGs belonged to *Cyanobacteriia, Polyangia*, and *Bacteroidia* MAGs. Eleven MAGs, including those from the genera *Thermohalobaculum, Jannaschia*, and *Litoreibacter*, as well as the most abundant MAG_91_1, were predicted to be capable of synthesizing the adenosylcobalamin under both anaerobic (M00924) and aerobic (M00925) conditions. Some MAGs were predicted to synthesize vitamin B_12_ only under anaerobic conditions, including those belonging to the genera *Waterburya, Phormidesmis*, and *Psychromonas*, while others only under aerobic conditions, such as members of the genus *Sulfitobacter*. Interestingly, different *Granulosicoccus* MAGs were predicted to encode different portions of the vitamin B_12_ pathways. MAG_57_47_20_2_19 encoded nearly the complete anaerobic adenosylcobalamin biosynthetic pathway, whereas MAG_66_3 and MAG_19_1 encoded only its terminal steps.

**Figure 4:**
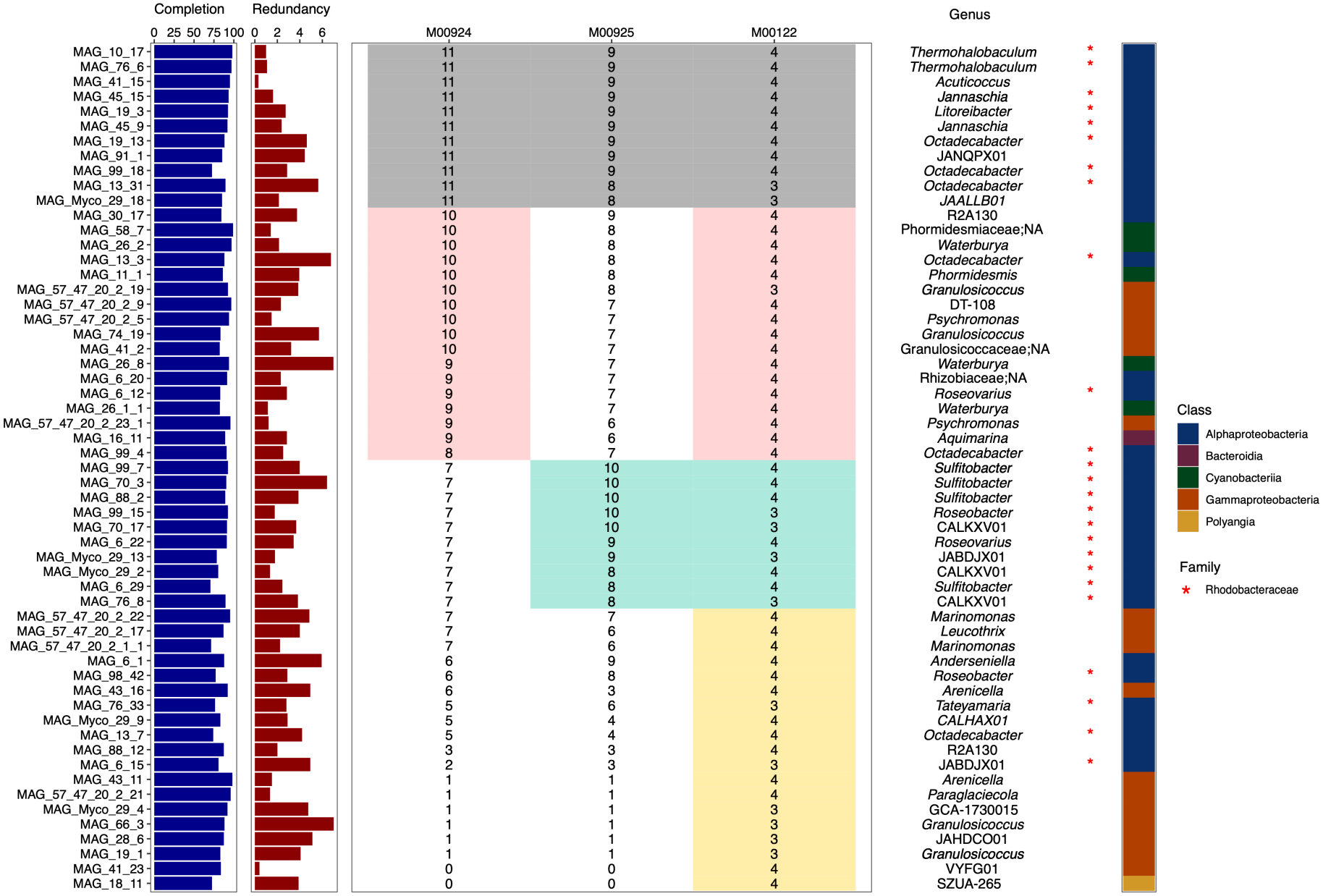
KEGG modules associated with vitamin B_12_ (adenosylcobalamin) biosynthesis. The numbers in each row indicate the number of pathways detected for each pathway within each MAG. Module M00924 (anaerobic pathway) comprises a total of 11 reactions, module M00925 (aerobic pathway) comprises 11 reactions, and module M00122 comprises 4 reactions. Grey indicates MAGs potentially capable of adenosylcobalamin biosynthesis under both anaerobic and aerobic conditions. Red indicates MAGs with potential capability under anaerobic conditions only, while green indicates capability under aerobic conditions only. Yellow highlights MAGs that appear to contain only the terminal portion of the adenosylcobalamin biosynthetic pathway. MAGs with completeness below 70% were excluded from this analysis.

### 4. Phylogenetically structured CAZyme and peptidase repertoires across MAGs

A total of 22,136 CAZymes and 12,332 peptidases were identified across the 242 MAGs (Supplementary tables 6 and 7). A linear regression model showed that MAG length was a significant positive predictor of the number of predicted CAZymes (p-value < 2.10⁻¹⁶, R² = 0.68) and peptidases (p-value = 3.10⁻⁶, R² = 0.65), suggesting that larger estimated MAG size to encode more CAZymes and peptidases. To account for this MAG size effect, CAZyme and peptidase abundances were normalized by MAG length and determined as the number of CAZymes or peptidases per megabase which were used in all subsequent analyses.

The functional profiles of MAGs were assessed using NMDS ordinations based on CAZyme (Figure 5A.1) and peptidase (Figure 5A.2) profiles. For CAZymes, the ordination showed a partial taxonomic separation of communities according to phylum, although some overlap among groups remained and the stress-value of the plots was high. This structuring was statistically significant (PERMANOVA, p-value= 0.001, R^2^=0.35, Figure 5A.1). Peptidase profiles exhibited also a phylogenetic structure, especially for *Planctomycetota* and *Verrucomicrobiota* which are clearly separated from *Bacteroidota* and *Pseudomonadota* (PERMANOVA, p-value=0.001 and R^2^=0.36) (Figure 5A.2). The two fungi, *Mycophycias ascophylli* and *Moheitospora sp*., expressed a smaller number of CAZymes per megabase (8 and 9 CAZyme per Mb, respectively, Figure 5B.1) compared with the bacterial community (Supplementary table 6). The genera *Algisphaera* and *Pricia* showed the highest number of CAZymes per megabase (54 and 52 CAZyme per Mb, respectively). *Sulfitobacter* showed the highest numbers of peptidase with 37 peptidases per Mb (Figure 5B.2).

**Figure 5:**
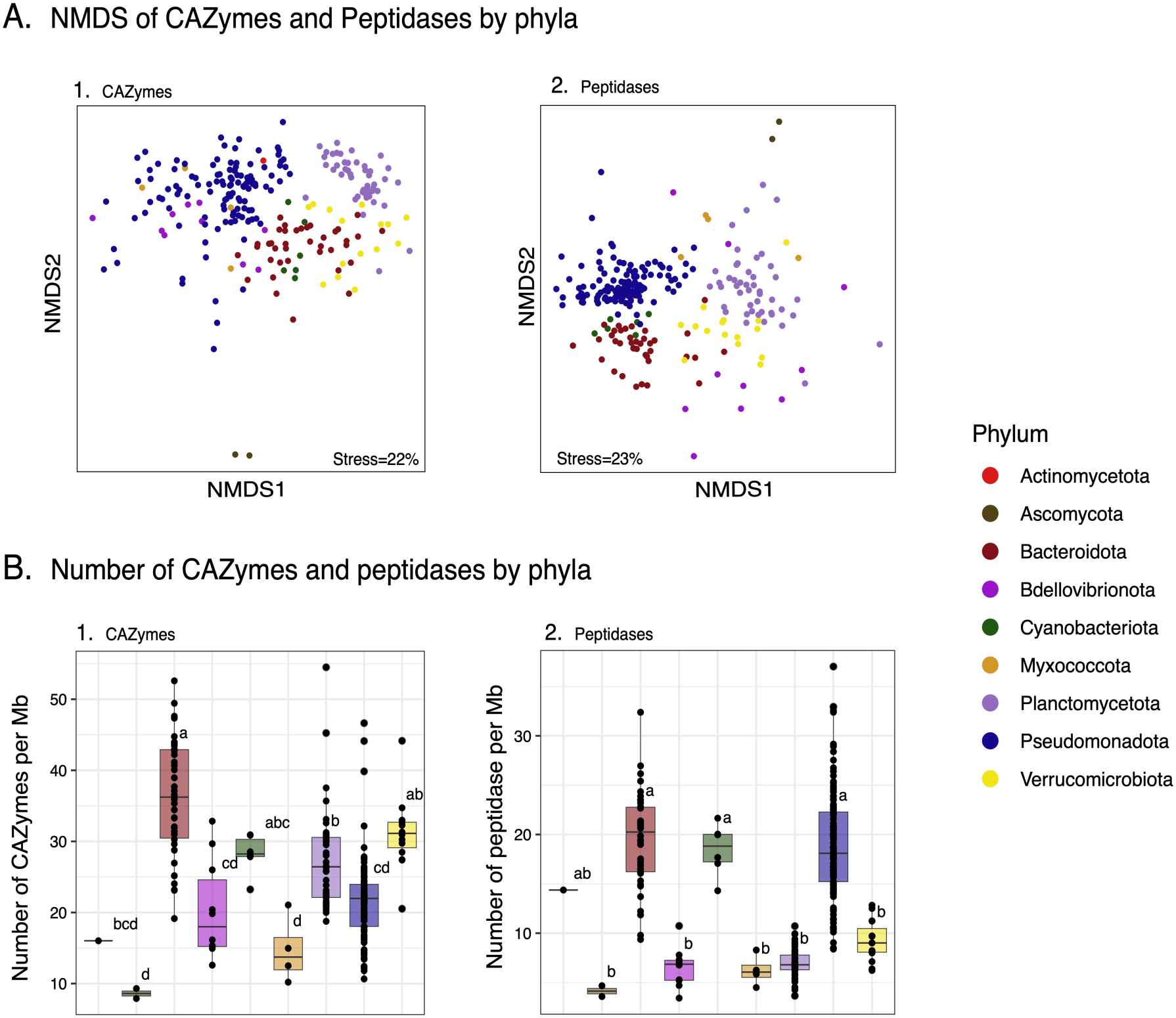
Variation in carbohydrate-active enzymes (CAZymes) and peptidases across phyla, normalized per megabase (Mb) of genome length. A. The NMDS ordinations are based on CAZyme (1, p-value = 0.033, F = 1.319, R^2^ = 0.04332) and peptidase (2, p-value = 0.001, F = 11.701, R^2^ = 0.28662) profiles of each MAG, colored by phylum. B. Number of CAZymes and peptidases across phyla, normalized per Mb of genome length. Different letters indicate statistically significant differences among phyla (p-value < 0.05).

### 5. Metabolic exchanges are greatest among bacteria within the same co-occurrence group

In a co-occurrence network from our previous study (Rousseau et al., 2025c), we identified 8 modules of Amplicon Sequence Variants (ASVs) (i.e., groups of microorganisms exhibiting similar co-occurrence patterns in the network) that putatively interact with one another. We hypothesized that bacteria belonging to the same module may complement each other metabolically, a property we estimated from their metabolic networks via our measure of potential metabolic cooperations or “added value”. By linking our MAGs with the previous metabarcoding dataset, we were able to assign MAGs to different modules and to estimate potential metabolic exchanges among microbial species and with the seaweed host within and across modules. A total of 65 MAGs were found in common with the metabarcoding analysis. The results show that, on average, there were slightly more potential complementarities between bacteria belonging to the same module (Wilcoxon, p-value=0.025, Figure 6A, see method section 8 for more details). Additionally, in this previous study, we identified some key species whose presence had a particularly high impact on the structure of the co-occurrence network. Our data show that these key species did not differ significantly from other bacteria with respect to their metabolic complementarity with the seaweed host (Figure 6B). However, these key species on average exhibited lower MAG completeness than the other MAGs (Figure 1D).

**Figure 6:**
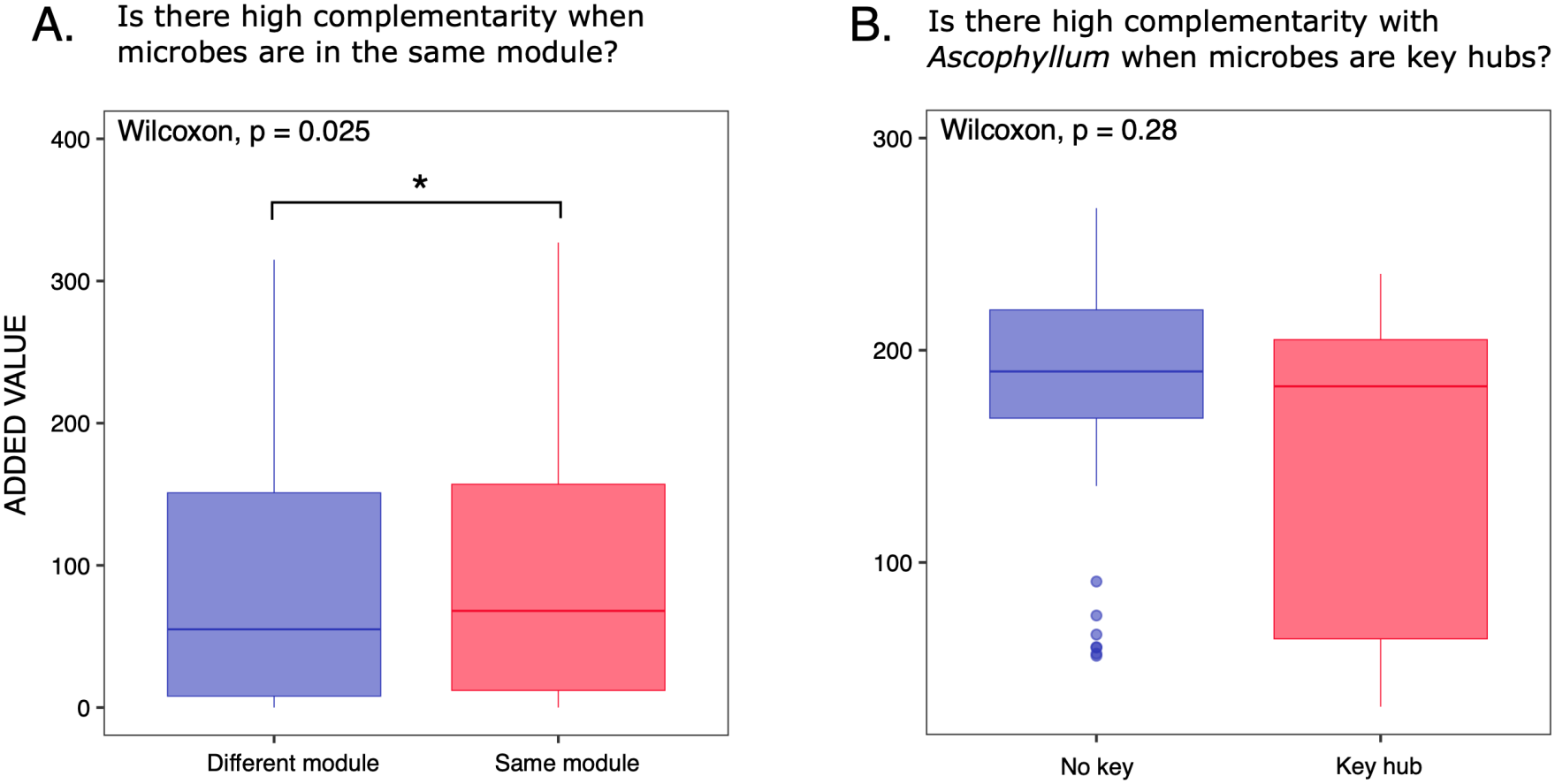
Metabolic complementary among Metagenome-Assembled Genomes (MAG) and *Ascophyllum nodosum* host. These MAGs are found in common with our previous metabarcoding study (Rousseau *et al*., 2025c) and belonged to specific modules (i.e., groups of microorganisms exhibiting similar co-occurrence presence in the network) that putatively interact with one another. A. Boxplots show the number of predicted metabolites gained through metabolic interactions (called added value) for MAGs belonging to the same co-occurrence module (blue) or to different modules (red). B. Boxplots show the number of metabolites exchanged between the brown seaweed *Ascophyllum nodosum* and key microbial hubs (red) or non-key hub (blue). Here significant differences are indicated by an asterisk.

## Discussion

### 1. Bacterial dominance reflects both biological reality and methodological bias

This study investigates the microbial diversity of the brown seaweed *Ascophyllum nodosum* over the course of a year. Consistent with previous studies of *A. nodosum* (Rousseau et al., 2025c) and brown seaweeds in general (Lachnit et al., 2009; Egan et al., 2013), it demonstrates that bacteria overwhelmingly dominate the microbial community. This bacterial predominance reflects their long-recognized role as key partners for brown macroalgae due to their high abundance, diversity, metabolic versatility, rapid growth and adaptability (Bengtsson et al., 2010; Egan et al., 2013). For all of these reasons, the bacterial communities have been the most studied compartment of the brown algal microbiome (Egan et al., 2013; Hollants et al., 2013; Singh and Reddy, 2014; Florez et al., 2017; de Mesquita et al., 2019; Capistrant-Fossa et al., 2021; Saha et al., 2024).

Seaweeds are also a home for other groups of microbes, such as eukaryotes, archaea, and viruses. Currently, only 5% of published studies on algal microbial partners focus on the diversity and distribution of eukaryotes (Vallet et al., 2018; Bonthond et al., 2022; Markussen Bjorbækmo et al., 2023; Marzinelli et al., 2024; Rousseau et al., 2025c). The recovery of the two fungal MAGs in this study therefore represents a step forward and provides opportunity to investigate their potential ecological roles within the *A. nodosum* holobiont. Similarly, no information about the viral community is yet available for *A. nodosum* while the evidence of viruses was revealed in other brown algae. For instance, the genome of the brown seaweed *Ectocarpus siliculosus* contains an integrated *Ectocarpus siliculosus* virus 1 (EsV-1) (Delaroque and Boland, 2008; Mckeown et al., 2025). Numerous members of *Siphoviridae, Myoviridae*, and other viruses were also detected in bleached kelp *Ecklonia radiata* (Beattie et al., 2018), and Saccharina japonica harbors a very high viral diversity (Zhao et al., 2024). The detection of 55 viral sequences provides a starting point for investigating virus-host interactions within the *A. nodosum* holobiont. Most of the detected viral sequences were bacteriophages, which may contribute to the regulation of bacterial population dynamics.

Nonpareil analysis revealed that sequencing effort captured on average 70–79% of the total microbial diversity across samples, giving confidence that the major members of the *A. nodosum* holobiont are represented in our dataset. However, as full saturation was not reached, some rare or low-abundance microbial members may remain underrepresented in our MAG collection. Taxonomic classification of all gene calls predicted across the co-assembly confirmed the presence of eukaryotic (3.3%), archaeal (0.34%), and viral (0.15%) sequences in the metagenome, yet none of archaea and viruses domains yielded MAGs, reflecting methodological limitations rather than true biological absence. *De novo* assembly of a metagenome is challenging. For instance, highly conserved sequences shared across genomes can break the assembly graph, while low-abundance species may not be sequenced at sufficient sequencing depth to enable reliable assembly (Lapidus and Korobeynikov, 2021). Additionally, current binning tools are optimized for prokaryotic features and can recover high-quality bacterial genomes. In contrast, eukaryotic genomes are large, with repetitive contents, which poses a significant challenge for these binning tools (Gómez-Pérez et al., 2026). Binners are inherently biased towards abundant microorganisms with sufficient read coverage, making the recovery of low-abundance genomes particularly challenging (Quince et al., 2017). Additionally, the SCG collection used to estimate the MAG quality may be not universal enough to target eukaryotic species, resulting in missing or low-quality score for several bins. Conversely, some microbial partners detected may randomly associated or environmentally acquired rather than true holobiont members. Future studies combining long-read metagenomics with an unsupervised binning tool, such as REMAG, may provide a more complete view with a better representation of non-bacterial microbial members for this holobiont (Gómez-Pérez et al., 2026; Belliardo et al., 2026).

### 2. From taxonomic variability to metabolic stability: a potential role for “microbial gardening”

Among the bacterial diversity, some phyla have been consistently identified in brown seaweeds, such as *Pseudomonadota* and *Bacteroidota*, (Goecke et al., 2013; Rousseau & Demoulinger et al., 2025; Brunet et al., 2025; Orel et al., 2025). At lower taxonomic levels, some genera associated with these phyla seem highly structured by seasonality. For example, the genera *Leucothrix* and *Arenicella* are present in winter, while *Sulfitobacter* and *Nonlabens* are most abundant in spring and summer (Figure 2). Such seasonal taxonomic shifts have already been reported in *A. nodosum* (Brunet et al., 2025; Rousseau et al., 2025c). In contrast, here we demonstrate that the metabolic functions associated with these bacteria remain stable (Figure 3). This overall stability suggests that the metabolic capacities of the holobiont are conserved over time, securing essential metabolic function despite seasonal turnover in microbial composition. Such functional redundancy is a common feature of microbial systems (Fernández et al., 1999; Burke et al., 2011; Louca et al., 2016b; Turnbaugh et al., 2009; Louca et al., 2016a; van der Loos et al., 2025). Interestingly, several studies have shown that functional profiles are more strongly associated with sample type rather than with taxonomic composition (Louca et al., 2018; Attlan et al., 2026). For instance, the bacterial community associated with the green seaweed *Ulva australis* are composed of taxonomically variable but functionally similar members, and their functional profile differs from that of the surrounding seawater (Burke et al., 2011). Taxonomic and functional compositions may be decoupled, suggesting the presence of additional factors shaping functional profiles (Louca et al., 2018). It is well established that seaweeds can recruit specific bacterial partners, thus enabling the preservation of holobiont stability, a process called “microbial gardening” (Saha and Weinberger, 2019). Building on this concept, we hypothesize that seaweed-associated bacterial communities are primarily shaped by the selection of specific metabolic capacities rather than by the enrichment of particular bacterial taxa. To further our understanding of the functional redundancy, a key next step would be to identify the conditions and environmental factors that contribute to maintaining a stable functional content by using metatranscriptomics and metabolomics analyses across different environmental conditions.

### 3. Microbial partners expand host metabolic capabilities

Even within the metabolically redundant metabolic processes, not all microbial functions are equally important, as some must be maintained for holobiont stability. Such essential functions may represent selective targets for the host. One of the best-characterized examples is the biosynthesis of vitamin B_12_ (cobalamin) (Croft et al., 2005). Seaweeds are unable to synthesize vitamin B_12_ and therefore rely on associated bacteria partners for its production (Warren et al., 2002). Whereas not all seaweeds require vitamin B_12_ (Banerjee and Matthews, 1990), *Ascophyllum nodosum* contains both a vitamin B_12_-independent methionine synthase gene (metE) and a vitamin B_12_-dependent methionine synthase gene (metH) (Denoeud et al., 2024), suggesting that it can benefit from the presence of vitamin B_12_ but is likely not strictly dependent on it. Vitamin B_12_ biosynthesis is one of the most complex metabolic pathways with many intermediary compounds and enzymes (Warren et al., 2002). Two main pathways have been identified: an anaerobic pathway, composed of 28 reactions and an aerobic pathway, composed by 27 reactions (MetaCyc database v.29.6, Caspi et al., 2020). In this study, the Rhodobacteraceae members represent major potential contributors to cobalamin biosynthesis through different metabolic strategies (Dogs et al., 2017). The genera Litoreibacter, Janneschia or *Octadecabacter* are predicted to synthetize cobalamin de novo by using both anaerobic and aerobic pathways (Figure 4), whereas *Sulfitobacter* and *Roseobacter* use only the anaerobic pathway. Other genera like *Marinomonas, Leucothrix* and *Paraglaciecola* possess only the genes encoding the last reactions of the B_12_ pathway, suggesting they may therefore be auxotroph. Interestingly, in our study several MAGs of *Granulosicoccus* show different potentials for cobalamin biosynthesis. Some MAGs can synthetize *de novo* as suggested in the literature (Weigel et al., 2022) while other are auxotroph, suggested by the presence of diverse Granulosicoccus species (Rousseau et al., 2025d) with potentially different ecological roles. We hypothesize that different members of the microbiome may collectively contribute to cobalamin availability through metabolic complementarity. We also hypothesize that the host preserves not only specific microbial members, but also key metabolic capacities, and the maintenance of this essential function by microbial partners constitutes an additional form of “microbial gardening”.

### 4. Seaweed-derived resources shape microbial specialization and metabolic cooperation

While the example of B_12_ biosynthesis highlights the potential interaction of *Ascophyllum nodosum* on associated on bacteria, the relationship is reciprocal. Bacteria also benefit substantially from living on the algal surface or inside its tissue. By continuously releasing organic compounds, the seaweed creates a favorable environment for the development of a biofilm (Dogs et al., 2017). The latter bears resemblance to a “second skin” (Steinberg and Kjelleberg, 2002; Goecke et al., 2010; Bengtsson et al., 2010; Wahl et al., 2010; Saha and Weinberger, 2019). The spatial proximity in this environment likely promotes microbial interactions including cooperation among bacteria through metabolic complementarity (Figure 6) and likely includes access to seaweed-derived carbon from the algal cell wall.

The seaweed cell wall is a rich source of carbon as it is composed of fucose-containing sulfated polysaccharides (Kloareg, 1984; Popper et al., 2011; Deniaud-Bouët et al., 2014). These sources of carbon are not equally accessible across the biofilm where microbial partners harbor distinct repertoires of carbohydrate-active enzymes (CAZymes) and peptidases (Figure 5). *Bacteroidota, Planctomycetota*, and *Verrucomicrobiota* exhibited a high abundance of CAZyme-encoding genes, particularly glycoside hydrolases (GHs) (Figure 5, Supplementary figure 5 Supplementary figure 6), consistent with their roles as algal polysaccharide degraders (Sichert et al., 2020; Orellana et al., 2022; Klimek et al., 2024). This functional specialization supports the idea that algal polysaccharide degradation may occur through microbial interactions, in which these three groups of degraders release oligosaccharides and metabolic intermediates that can be used by other microbial members of the biofilm. Together, these findings suggest that the functional organization of the *A. nodosum* microbiome results from both host-driven selection and resource availability, where alga-derived compounds act as selective pressure for specific microbial degraders.

Beyond their ecological role, the recovery of the 15 *Verrucomicrobiota* MAGs constitutes an important step toward a better understanding of their functional contribution within the *A. nodosum* microbiome. *Verrucomicrobiota* remain underrepresented in genomic studies because many members are difficult to cultivate. The availability of these newly reconstructed MAGs provides an opportunity to investigate their metabolic potential, particularly regarding the degradation of complex algal polysaccharides and their possible contribution to carbon cycling within the holobiont (Sichert et al., 2026; Wilkie et al., 2026)

### 5. Key microbial partners as targets for future functional investigations

Although this study highlights community-level patterns of functional organization, several microbial partners emerge as priority candidates for future functional investigations because of their abundance, persistence, or predicted ecological roles within the holobiont.

*Ascophyllum nodosum* exhibits a simple and stable fungal community, composed of two main fungi, *Mycophycias ascophylli* and *Moheitospora* sp. (Rousseau *et al*., 2025c), while other brown and red macroalgae usually harbor higher fungal diversity (Bonthond et al., 2022; Rousseau & Demoulinger *et al*., 2025). However, these apparent differences in other macroalgae should be interpreted with caution. If fungi are not abundant in a sample, molecular approaches could detect rare fungal taxa, resulting in an apparent increase in diversity. Regardless of whether this is a phenomenon specific to *A. nodosum* or a general trend, this raises the question of how such a low-diversity fungal community is maintained. The low fungal diversity may result from competitive interactions between these fungi and other eukaryotic microorganisms, potentially mediated by antifungal compounds (Wang et al., 2016). Bacteria may also regulate fungal behavior to prevent host degradation. Indeed, in the *A. nodosum* holobiont, the absence of surface bacteria has been shown to trigger *M. ascophylli* hyphae to penetrate host tissues leading to their degradation (Fries, 1988). These observations open new avenues for investigating fungal-fungal, fungal-bacterial, and fungal-host interactions within the *A. nodosum* holobiont.

The dominant fungus *M. ascophylli*, belonging to the class Dothideomycetes, has been described as a potentially obligate endophyte of *A. nodosum* (Garbary *et al*., 2015). To date, this fungus has never been found in a free-living state, and *A. nodosum* is never observed without it, as indicated in our temporal sampling (Rousseau *et al*., 2025c) and in previous studies (Garbary, 2009). This close association suggests a long-term coevolutionary relationship, in which *M. ascophylli* may influence host fitness by protecting *A. nodosum* against desiccation, deterring herbivory, and modify thallus development (Garbary *et al*., 2015). *Moheitospora* sp., belonging to the class Sordariomycetes, is also associated with the brown seaweed *Pelvetia canaliculata* (Bonthond *et al*., 2022), but the partial ITS sequences of *Moheitospora* found in *P. canaliculata* and *A. nodosum* share only 97% of sequence identity, which may suggest a host specificity (Rousseau *et al*., 2025a). Together, these observations suggest that both fungi are highly adapted to *A. nodosum* and may represent key components of its core mycobiome.

Among the bacterial community, one *Alphaproteobacterium* affiliated with *Geminicoccaceae* (MAG_91_1) emerges as another priority candidate. It represents the most abundant bacterial MAG in terms of read coverage, recovered in this study and is predominantly present in winter, consistent with our previous metabarcoding analysis (Figure 2, Rousseau *et al*., 2025d). We hypothesize that this bacterium colonizes the seaweed surface and that its decline after winter may be linked to the epidermal shedding described, a process in which small pieces of the seaweed detach from the thallus surface (Filion-Myklebust and Norton, 1981). This metagenomic study revealed the genetic potential of this bacterium for *de novo* cobalamin biosynthesis under both aerobic and anaerobic conditions. Its high abundance, seasonal dynamics, and predicted metabolic capacities make this bacterium a prime target for future functional studies.

The complexity of cultivating *M. ascophylli*, together with the fact that the *Alphaproteobacterium* remains uncultured to date, means that we have to rely exclusively on metagenomic data to obtain their genomes. The *M. ascophylli* and the *Alphaproteobacterium* MAGs generated in this study are a promising starting point but remain highly fragmented (1130 and 838 contigs, respectively, Supplementary table 2) due to the short-read lengths of the NovaSeq sequencer. Additionally, they are not complete (93.7% and 85%), and marker genes such as the 28S rRNA gene are only partially present in the *M. ascophylli* MAG. One perspective to further improve these MAGs is to use long-read metagenomic sequencing coupled with an adaptive sampling method to enrich *M. ascophylli* reads and increase its sequencing coverage (Martin *et al*., 2022). More complete and less fragmented genomes would enable a more detailed characterization of the lifestyles, evolutionary histories, and metabolic requirements of these key microbial partners, potentially offering insights for developing effective cultivation strategies.

## Conclusion

Overall, this study provides a comprehensive analysis of the *Ascophyllum nodosum* holobiont. The holobiont is an integrated system, where complementary interactions occur between the host and its microbiota, but also among microbial members. The bacterial dominance in the MAG collection likely reflects both the ecological features of this seaweed holobiont and the current methodological limitations. Despite taxonomic turnover, the functional potential of the holobiont is stable across seasons and the biosynthesis of essential metabolic compounds, like cobalamin, is maintained. We hypothesize that specialized microbial partners cooperate to degrade complex algal polysaccharides, releasing oligosaccharides and metabolic intermediates that support other members of the biofilm. Beyond these ecological insights, the reconstructed MAG collection provides a valuable genomic resource to investigate the key microbial partners and functions underlying the *A. nodosum* holobiont.

## Acknowledgments

We would like to thank Gwenn Tanguy (Integrative Biology of Marine Models (LBI2M, UMR 8227), Station Biologique de Roscoff, Sorbonne University, CNRS, France) for her help with metagenomic library preparation. We also would like to thank Arnaud Belcour (Inria, University Grenoble Alpes and LIPhy, CNRS, University Grenoble Alpes) for insightful discussions and reflections on MAG completion. We also thank for their support, the Genomer platform and the Roscoff Bioinformatics platform, ABIMS (http://abims.sb-roscoff.fr), respectively part of EMBRC-France (financially supported by the Investments of the Future program, ANR-10-INSB-02), of the Institut Français de Bioinformatique (ANR-11-INBS-0013), and of the BioGenouest network.

## Declarations

### Availability of data and material

The raw sequence reads and metadata are available in the European Nucleotide Archive (ENA) database under BioProject PRJEB127903, sample accession numbers ERS31435969-ERS31435984, co-assembly accession number ERZ30259791. Metagenome-assembled genome accession numbers are available in Supplementary table 2. Genome-scale metabolic network of *Ascophyllum nodosum* and the seawater seed are available on Zenodo (10.5281/zenodo.24326067). Scripts are available on GitHub (https://github.com/rssco/metag_ascophyllum).

### Authors’ contributions

CR, CL and SD designed and conceptualized the research. CR collected samples, performed laboratory work, analyzed data and wrote the manuscript. EC provided helpful advice on bioinformatic tools, analysis strategies throughout the project and contributed funding. PHG and GV helped for the reconstruction of the metabolic network of *Ascophyllum nodosum*. JG, SB and AS helped to conceptualize the metabolic complementarity. SR collected samples. PP provided funding and reviewed the manuscript. CL and SD collected samples, supervised the research, reviewed the manuscript and provided funding.

## Supplementary figures

**Supplementary figure 1.**
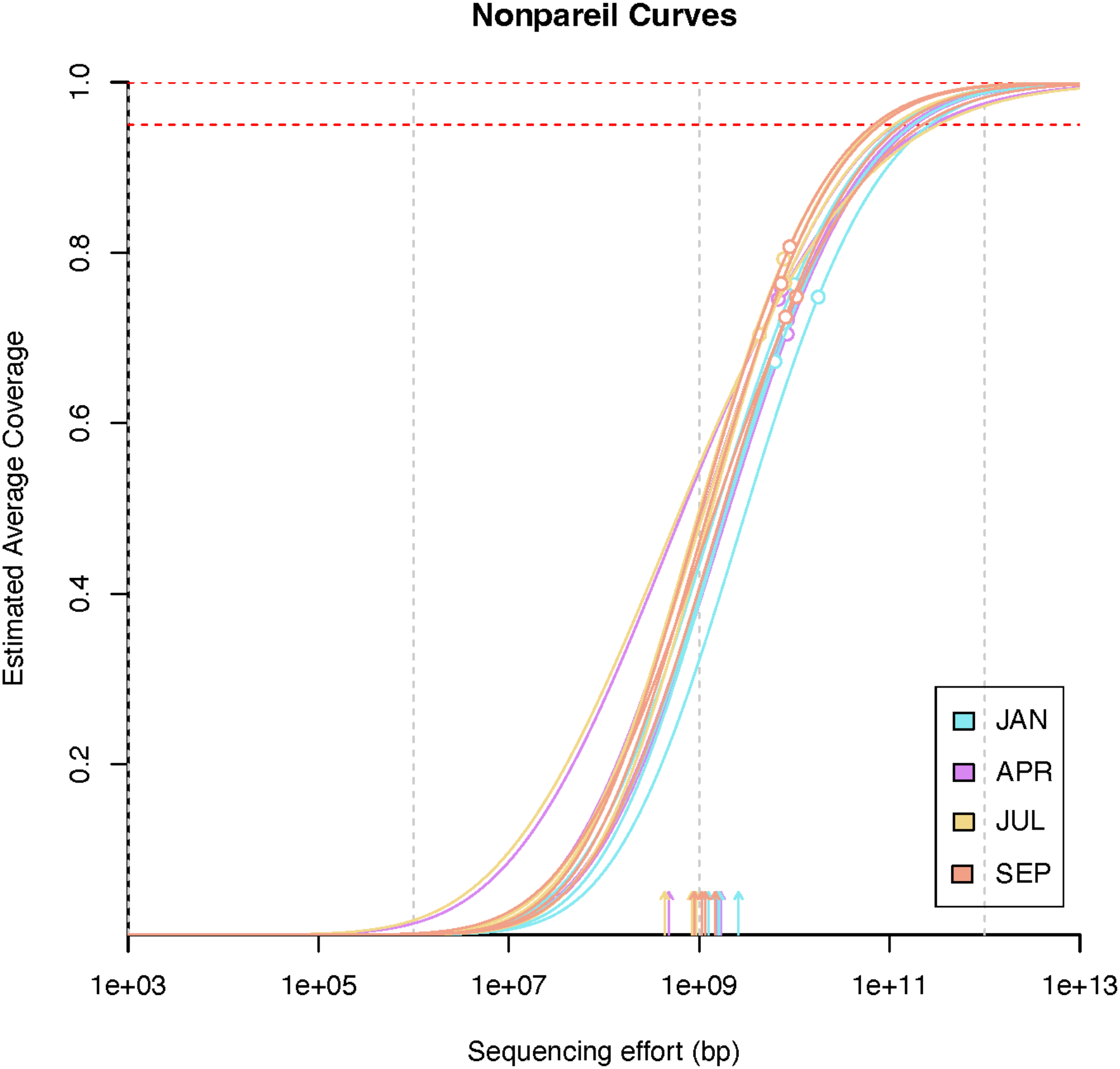
Nonpareil rarefaction curves for seasonal metagenomes. Each curve represents the estimated average coverage as a function of sequencing effort (bp) for samples collected in January (JAN), April (APR), July (JUL), and September (SEP). The dashed horizontal line indicates the 0.95 coverage threshold. Vertical arrows indicate the actual sequencing effort achieved for each sample.

**Supplementary figure 2.**
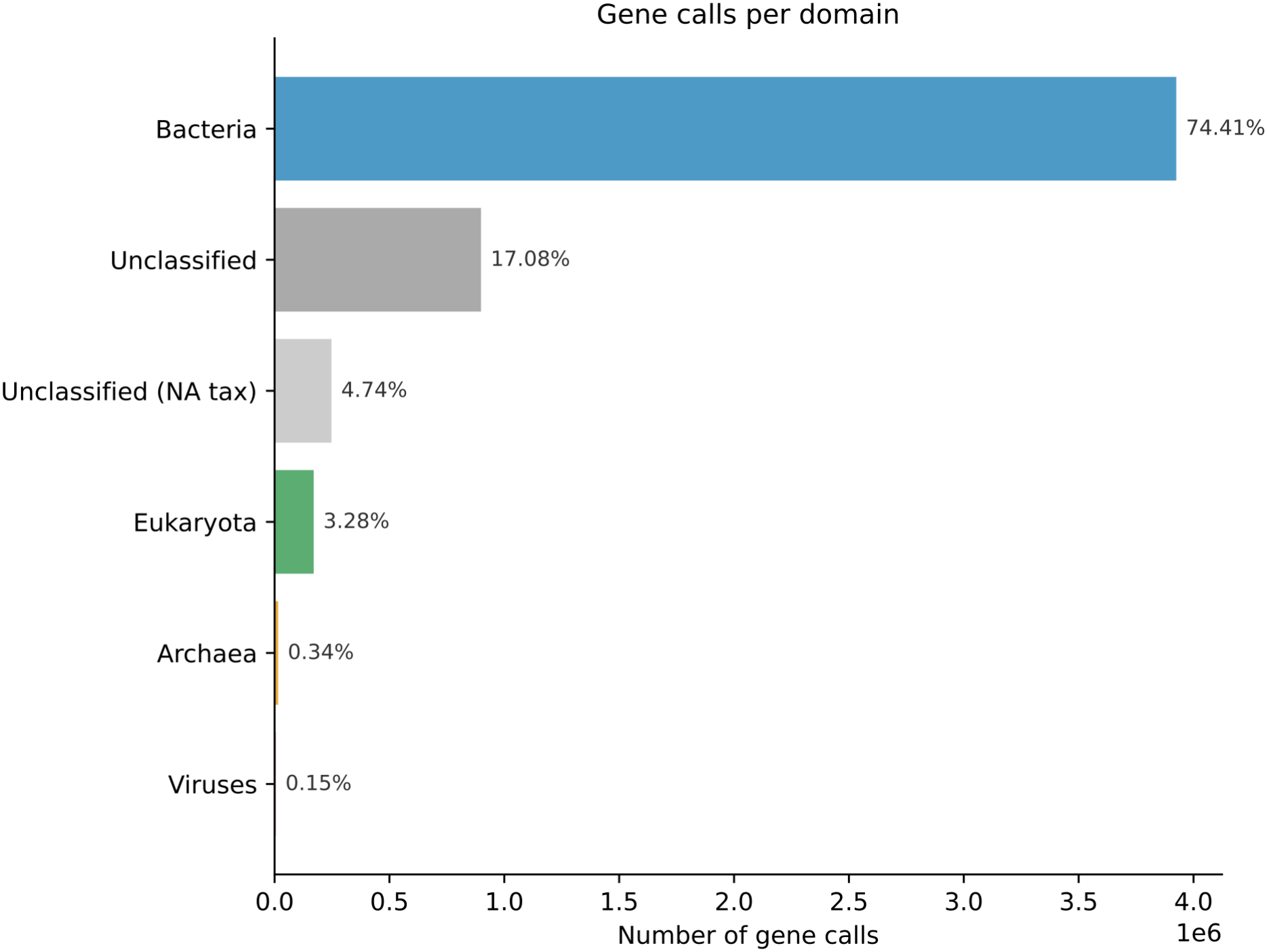
Taxonomic classification of predicted gene calls in the *Ascophyllum nodosum* co-assembly metagenome. Gene calls predicted from assembled contigs were classified against the NCBI nr database including eukaryotic sequences using Kaiju v.1.10.1.

**Supplementary figure 3.**
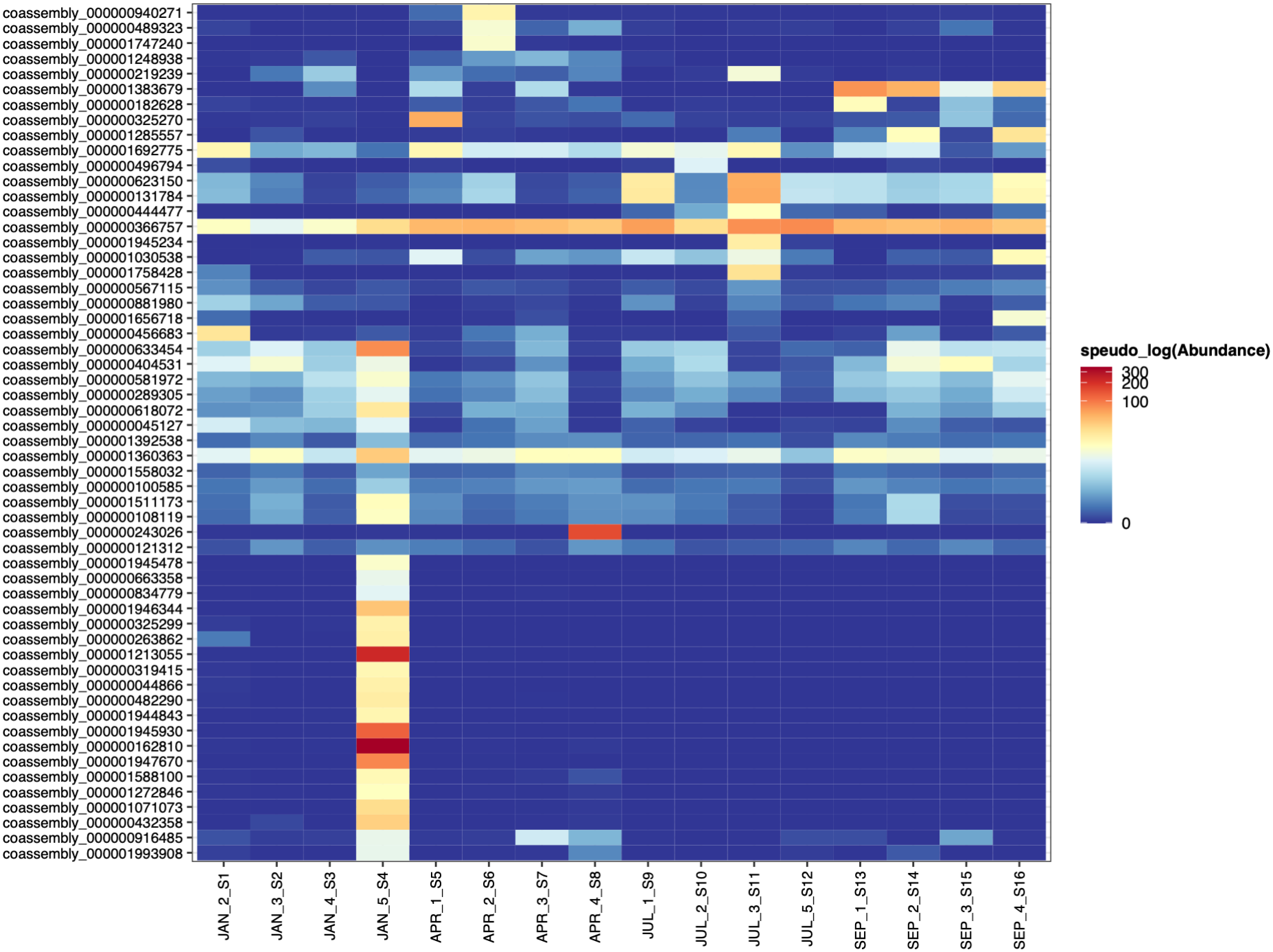
Mean read coverage of each viral sequence across the 16 samples. The stronger the red, the more abundant is the KEGG module. Spearman correlation was used to assess the relationship between viral abundance patterns and sampling order.

**Supplementary figure 4.**
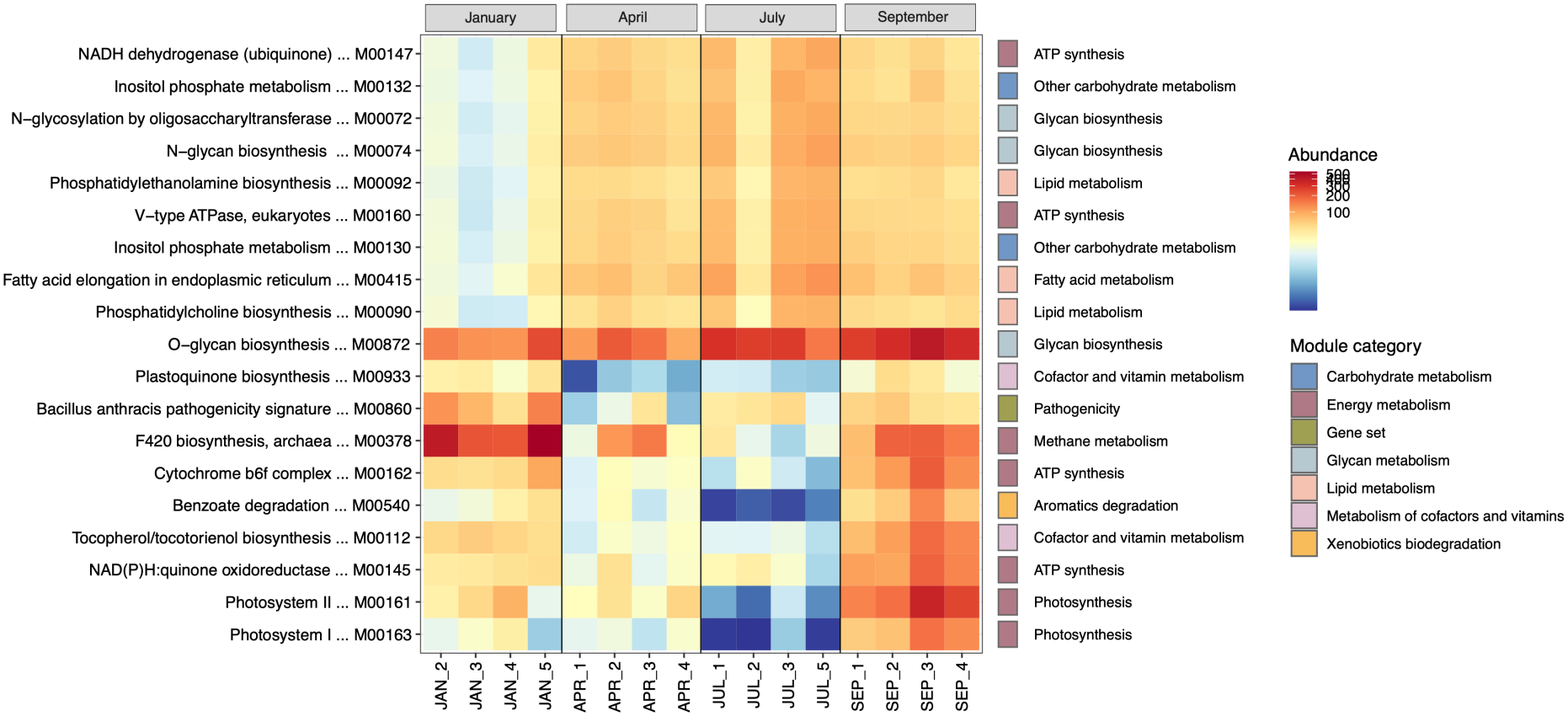
Mean coverage variation of the KEGG modules across the 16 samples. The heatmap shows only the KEGG module with a permissive, adjusted p-value threshold of 0.20 (ANOVA and Kruskal-Wallis tests, see method section 7). The module name is written on the left and the module subcategory is written on the right. The stronger the red, the more abundant is the KEGG module. Spearman correlation was used to assess the relationship between MAG abundance patterns and sampling order.

**Supplementary figure 5.**
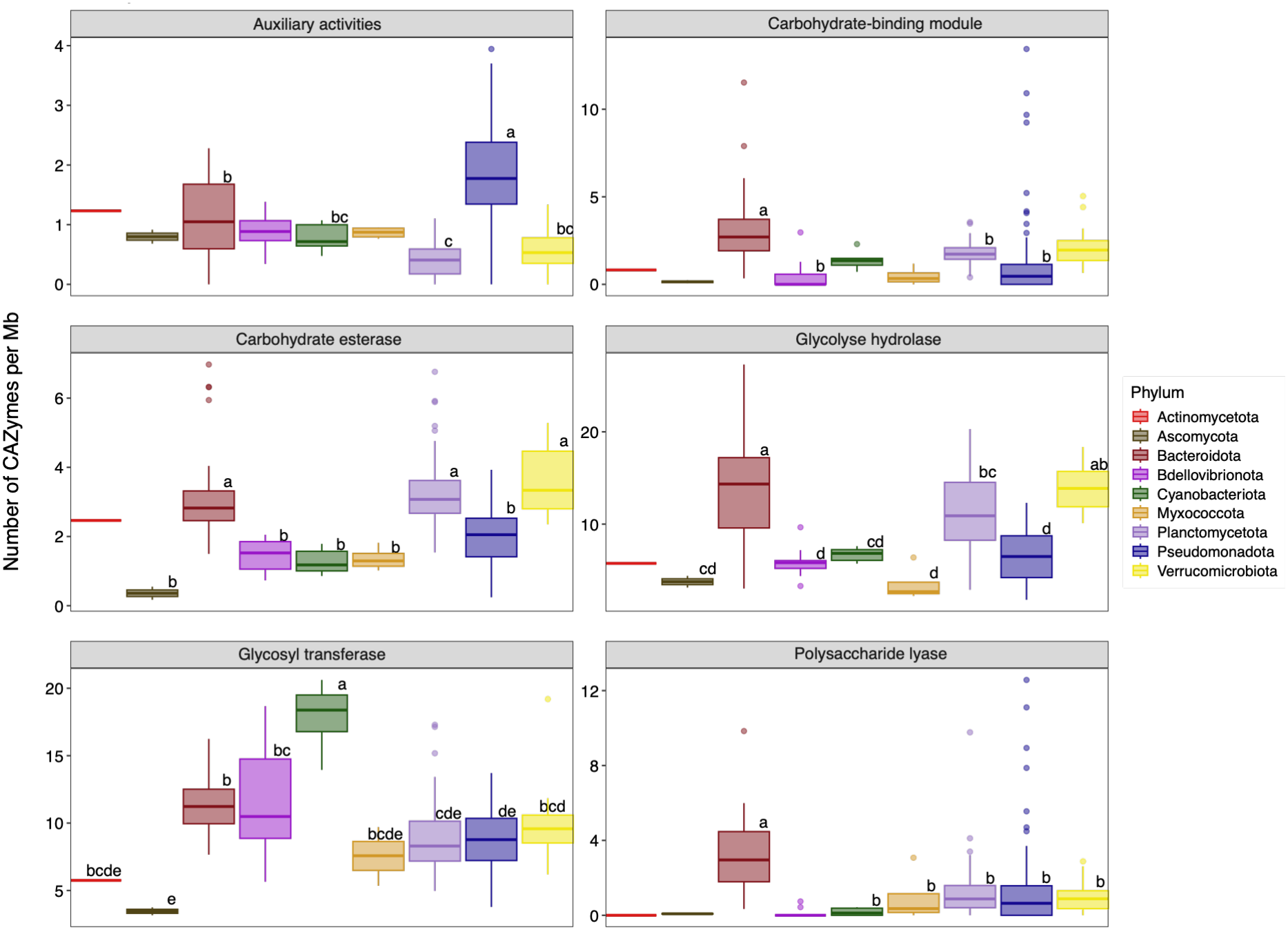
The boxplot shows the number of carbohydrate-active enzyme (CAZymes) per megabase (Mb) across phyla, separated by peptidase family. Different letters indicate statistically significant differences among phyla (p-value < 0.05). The absence of letters indicates that no statistically significant differences were detected among phyla.

**Supplementary figure 6.**
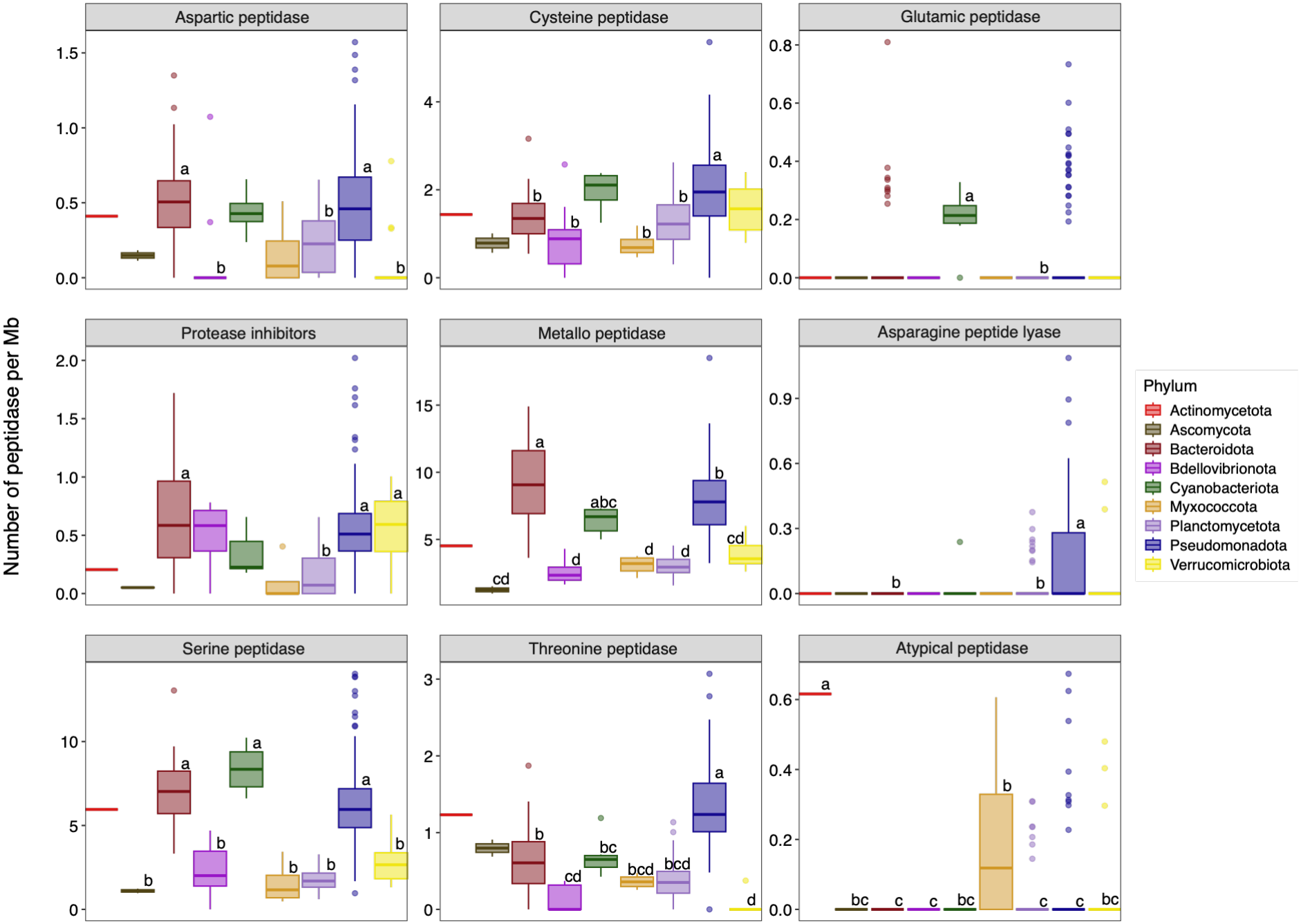
The boxplot shows the number of peptidases per megabase (Mb) across phyla, separated by peptidase family. Different letters indicate statistically significant differences among phyla (p-value < 0.05). The absence of letters indicates that no statistically significant differences were detected among phyla.

## Supplementary tables

Supplementary table 1: Number of raw reads after sequencing. The number of reads belonging to the host per sample is described (Raw reads without host and % host part)

Supplementary table 2: Metagenome-Assembled genome characteristics and their accession numbers in the European Nucleotide Archive (ENA). The completion and redundancy for each MAG were provided by checkM and BUSCO (Eukaryota_odb10), for bacterial and fungal MAG respectively. The taxonomy affiliation was performed by gtdb-tk for bacteria. For the two fungal MAGs, their taxonomies were completed with the NCBI NR. The Sum_abundance column corresponds to the sum of read abundance, defined as the mean coverage of a contig divided by the overall mean coverage of the sample.

Supplementary table 3: Viral sequence characteristics found by the VirSorter and HMM methods

Supplementary table 4: Relative read abundances of each MAG across samples. Relative read abundance is defined as the mean coverage of a contig divided by the overall mean coverage of the sample.

Supplementary table 5: Mean read coverage of each viral sequence across samples

Supplementary table 6: Number of carbohydrate-active enzymes (CAZymes) families found in each MAGs, expressed by CAZyme per megabase (Mb). GH: Glycolyse hydrolase, GT: Glycosyl transferase, PL: Polysaccharide lyase, CE: Carbohydrate esterase, AA: Auxiliary activities, CBM: Carbohydrate-binding module.

Supplementary table 7: Number of peptidase families found in each MAG, expressed by peptidase per megabase (Mb). A: Aspartic peptidase. C: Cysteine peptidase. G: Glutamic peptidase. I: Protease inhibitors. M: Metallo peptidase. N: Asparagine peptide lyase. P: Mixed peptidase. S: Serine peptidase. T: Threonine peptidase. U and X: Atypical peptidase.

## References

Alneberg, J., Bjarnason, B.S., de Bruijn, I., Schirmer, M., Quick, J., Ijaz, U.Z., Lahti, L., Loman, N.J., Andersson, A.F., and Quince, C. 2014. Binning metagenomic contigs by coverage and composition. Nat. Methods 11, 1144–1146.

Attlan, O., Pessarrodona, A., and Wernberg, T. 2026. Trait-based functional shifts in seaweed communities across a temperature gradient. Ann. Bot. mcag126.

Banerjee, R.V., and Matthews, R.G. 1990. Cobalamin-dependent methionine synthase. FASEB J. Off. Publ. Fed. Am. Soc. Exp. Biol. 4, 1450–1459.

Beattie, D.T., Lachnit, T., Dinsdale, E.A., Thomas, T., and Steinberg, P.D. 2018. Novel ssDNA viruses detected in the virome of bleached, habitat-forming kelp Ecklonia radiata. Front. Mar. Sci. 4, 441.

Belcour, A., Frioux, C., Aite, M., Bretaudeau, A., Hildebrand, F., and Siegel, A. 2020. Metage2Metabo, microbiota-scale metabolic complementarity for the identification of key species. eLife 9, e61968.

Belliardo, C. et al. 2026. Accurate MAG reconstruction from a complex soil microbiome through combined short- and HiFi long-reads metagenomics. Environ. Microbiome.

Bengtsson, M.M., Sjøtun, K., and Øvreås, L. 2010. Seasonal dynamics of bacterial biofilms on the kelp Laminaria hyperborea. Aquat. Microb. Ecol. 60, 71–83.

Bonthond, G., Barilo, A., Allen, R.J., Cunliffe, M., and Krueger-Hadfield, S.A. 2022. Fungal endophytes vary by species, tissue type, and life cycle stage in intertidal macroalgae. J. Phycol. 58, 330–342.

Brunet, M., Le Duff, N., Barbeyron, T., and Thomas, F. 2025. Year-round quantification, structure and dynamics of epibacterial communities from diverse macroalgae reveal a persistent core microbiota and strong host specificities. Environ. Microbiol. Rep. 17, e70077.

Burke, C., Steinberg, P., Rusch, D., Kjelleberg, S., and Thomas, T. 2011. Bacterial community assembly based on functional genes rather than species. Proc. Natl. Acad. Sci. 108, 14288–14293.

Capistrant-Fossa, K.A. et al. 2021. The microbiome of the habitat-forming brown alga Fucus vesiculosus (Phaeophyceae) has similar cross-Atlantic structure that reflects past and present drivers1. J. Phycol. 57, 1681–1698.

Caspi, R., Billington, R., Keseler, I.M., Kothari, A., Krummenacker, M., Midford, P.E., Ong, W.K., Paley, S., Subhraveti, P., and Karp, P.D. 2020. The MetaCyc database of metabolic pathways and enzymes - a 2019 update. Nucleic Acids Res. 48, D445–D453.

Chaumeil, P.-A., Mussig, A.J., Hugenholtz, P., and Parks, D.H. 2022. GTDB-Tk v2: memory friendly classification with the genome taxonomy database. Bioinformatics 38, 5315–5316.

Chen, S. 2023. Ultrafast one-pass FASTQ data preprocessing, quality control, and deduplication using fastp. iMeta 2, e107.

Croft, M.T., Lawrence, A.D., Raux-Deery, E., Warren, M.J., and Smith, A.G. 2005. Algae acquire vitamin B_12_ through a symbiotic relationship with bacteria. Nature 438, 90–93.

Croft, M.T., Warren, M.J., and Smith, A.G. 2006. Algae need their vitamins. Eukaryot. Cell 5, 1175–1183.

Delaroque, N., and Boland, W. 2008. The genome of the brown alga Ectocarpus siliculosus contains a series of viral DNA pieces, suggesting an ancient association with large dsDNA viruses. BMC Evol. Biol. 8, 110.

Deniaud-Bouët, E., Kervarec, N., Michel, G., Tonon, T., Kloareg, B., and Hervé, C. 2014. Chemical and enzymatic fractionation of cell walls from Fucales: insights into the structure of the extracellular matrix of brown algae. Ann. Bot. 114, 1203–1216.

Denoeud, F. et al. 2024. Evolutionary genomics of the emergence of brown algae as key components of coastal ecosystems. Cell 187, 6943–6965.e39.

Dittami, S.M. et al. 2021. A community perspective on the concept of marine holobionts: current status, challenges, and future directions. PeerJ 9, e10911.

Dogs, M., Wemheuer, B., Wolter, L., Bergen, N., and Et., A. 2017. Rhodobacteraceae on the marine brown alga Fucus spiralis are abundant and show physiological adaptation to an epiphytic lifestyle. Syst. Appl. Microbiol.

Egan, S., Harder, T., Burke, C., Steinberg, P., Kjelleberg, S., and Thomas, T. 2013. The seaweed holobiont: understanding seaweed–bacteria interactions. FEMS Microbiol. Rev. 37, 462–476.

Eren, A.M. et al. 2021. Community-led, integrated, reproducible multi-omics with anvi’o. Nat. Microbiol. 6, 3–6.

Fernández, A., Huang, S., Seston, S., Xing, J., Hickey, R., Criddle, C., and Tiedje, J. 1999. How stable is stable? Function versus community composition. Appl. Environ. Microbiol. 65, 3697– 3704.

Filion-Myklebust, C., and Norton, T.A. 1981. Epidermis shedding in the brown seaweed Ascophyllum nodosum (L.) Le Jolis, and its ecological significance. 2, 45–51.

Florez, J.Z., Camus, C., Hengst, M.B., and Buschmann, A.H. 2017. A functional perspective analysis of macroalgae and epiphytic bacterial community interaction. Front. Microbiol. 8.

Galperin, M.Y., Wolf, Y.I., Makarova, K.S., Vera Alvarez, R., Landsman, D., and Koonin, E.V. 2021. COG database update: focus on microbial diversity, model organisms, and widespread pathogens. Nucleic Acids Res. 49, D274–D281.

Garbary, D. 2009. Why is Ascophyllum nodosum not a lichen? IAVI Rep. Newsl. Int. AIDS Vaccine Res. 41, 34–35.

Garbary, D.J., Brown, N.E., Macdonell, H.J., and Toxopeus, J. 2015. Ascophyllum and its symbionts ? A complex symbiotic community on North Atlantic Shores, pp. 547–572. Algal and Cyanobacteria Symbioses. WORLD SCIENTIFIC (EUROPE).

Goecke, F., Labes, A., Wiese, J., and Imhoff, J. 2010. Chemical interactions between marine macroalgae and bacteria. Mar. Ecol. Prog. Ser. 409, 267–300.

Goecke, F., Labes, A., Wiese, J., and Imhoff, J.F. 2013. Phylogenetic analysis and antibiotic activity of bacteria isolated from the surface of two co-occurring macroalgae from the Baltic Sea. Eur. J. Phycol. 48, 47–60.

Gómez-Pérez, D., Raguideau, S., Warring, S., James, R., Hildebrand, F., and Quince, C. 2026. REMAG: recovery of eukaryotic genomes from metagenomic data using contrastive learning. 2026.03.05.709928.

Guo, J. et al. 2021. VirSorter2: a multi-classifier, expert-guided approach to detect diverse DNA and RNA viruses. Microbiome 9, 37.

Gurbich, T.A. et al. 2023. MGnify Genomes: A Resource for Biome-specific Microbial Genome Catalogues. J. Mol. Biol. 435, 168016.

Hamon-Giraud, P., Pinto, B.B., Got, J., Rousseau, C., Thomas, F., Corre, E., Dittami, S., Markov, G., and Siegel, A. 2025. Methods for a species-specific genome-scale metabolic model designed for eukaryotes and applied to the Ascophyllum nodosum macroalga, p. 109. hal.

Hollants, J., Leliaert, F., De Clerck, O., and Willems, A. 2013. What we can learn from sushi: a review on seaweed–bacterial associations. FEMS Microbiol. Ecol. 83, 1–16.

Hyatt, D., Chen, G.-L., LoCascio, P.F., Land, M.L., Larimer, F.W., and Hauser, L.J. 2010. Prodigal: prokaryotic gene recognition and translation initiation site identification. BMC Bioinformatics 11, 119.

Klimek, D., Herold, M., and Calusinska, M. 2024. Comparative genomic analysis of Planctomycetota potential for polysaccharide degradation identifies biotechnologically relevant microbes. BMC Genomics 25, 523.

Kloareg, B. 1984. Isolation and analysis of cell walls of the brown marine algae Pelvetia canaliculata and Ascophyllum nodosum. Physiol. Veg. 22, 47–56.

Lachnit, T., Blümel, M., Imhoff, J., and Wahl, M. 2009. Specific epibacterial communities on macroalgae: phylogeny matters more than habitat. Aquat. Biol. 5, 181–186.

Langmead, B., and Salzberg, S.L. 2012. Fast gapped-read alignment with Bowtie 2. Nat. Methods 9, 357–359.

Lapidus, A.L., and Korobeynikov, A.I. 2021. Metagenomic data assembly - The way of decoding unknown microorganisms. Front. Microbiol. 12, 613791.

Li, D., Liu, C.-M., Luo, R., Sadakane, K., and Lam, T.-W. 2015. MEGAHIT: an ultra-fast single-node solution for large and complex metagenomics assembly via succinct de Bruijn graph. Bioinformatics 31, 1674–1676.

van der Loos, L.M., Eriksson, B.K., and Falcão Salles, J. 2019. The macroalgal holobiont in a changing sea. Trends Microbiol. 27, 635–650.

van der Loos, L.M., Steinhagen, S., Stock, W., Weinberger, F., D’hondt, S., Willems, A., and De Clerck, O. 2025. Low functional change despite high taxonomic turnover characterizes the Ulva microbiome across a 2000-km salinity gradient. Sci. Adv. 11, eadr6070.

Louca, S. et al. 2018. Function and functional redundancy in microbial systems. Nat. Ecol. Evol. 2, 936–943.

Louca, S., Jacques, S.M.S., Pires, A.P.F., Leal, J.S., Srivastava, D.S., Parfrey, L.W., Farjalla, V.F., and Doebeli, M. 2016a. High taxonomic variability despite stable functional structure across microbial communities. Nat. Ecol. Evol. 1, 0015.

Louca, S., Parfrey, L.W., and Doebeli, M. 2016b. Decoupling function and taxonomy in the global ocean microbiome. Science 353, 1272–1277.

Manni, M., Berkeley, M.R., Seppey, M., Simão, F.A., and Zdobnov, E.M. 2021. BUSCO update: Novel and streamlined workflows along with broader and deeper phylogenetic coverage for scoring of eukaryotic, prokaryotic, and viral genomes. Mol. Biol. Evol. 38, 4647– 4654.

Markussen Bjorbækmo, M.F., Brodie, J., Krabberød, A.K., Logares, R., Fuss, J., Fredriksen, S., Wold-Dobbe, A., Shalchian-Tabrizi, K., and Bass, D. 2023. 18S rDNA gene metabarcoding of microeukaryotes and epi-endophytes in the holobiome of seven species of large brown algae. J. Phycol. 59, 859–878.

Martens, J.H., Barg, H., Warren, M.J., and Jahn, D. 2002. Microbial production of vitamin B_12_. Appl. Microbiol. Biotechnol. 58, 275–285.

Martin, M., Barbeyron, T., Martin, R., Portetelle, D., Michel, G., and Vandenbol, M. 2015. The cultivable surface microbiota of the brown alga Ascophyllum nodosum is enriched in macroalgal-polysaccharide-degrading bacteria. Front. Microbiol. 6, 1487.

Martin, S., Heavens, D., Lan, Y., Horsfield, S., Clark, M.D., and Leggett, R.M. 2022. Nanopore adaptive sampling: a tool for enrichment of low abundance species in metagenomic samples. Genome Biol. 23, 11.

Marzinelli, E.M., Thomas, T., Vadillo Gonzalez, S., Egan, S., and Steinberg, P.D. 2024. Seaweeds as holobionts: Current state, challenges, and potential applications. J. Phycol. 60, 785–796.

Mckeown, D., Cormier, A., Schroeder, D., Couloux, A., Tadrent, N., Cock, J.M., and Corre, E. 2025. Multiple, diverse endogenous giant virus elements within the genome of a brown alga. Virus Evol. 11, veaf009.

de Mesquita, M.M.F., Crapez, M.A.C., Teixeira, V.L., and Cavalcanti, D.N. 2019. Potential interactions bacteria-brown algae. J. Appl. Phycol. 31, 867–883.

Minh, B.Q., Schmidt, H.A., Chernomor, O., Schrempf, D., Woodhams, M.D., von Haeseler, A., and Lanfear, R. 2020. IQ-TREE 2: New models and efficient methods for phylogenetic inference in the genomic era. Mol. Biol. Evol. 37, 1530–1534.

Mölder, F. et al. 2021. Sustainable data analysis with Snakemake. F1000Research 10, 33.

Nayfach, S., Camargo, A.P., Schulz, F., Eloe-Fadrosh, E., Roux, S., and Kyrpides, N.C. 2021. CheckV assesses the quality and completeness of metagenome-assembled viral genomes. Nat. Biotechnol. 39, 578–585.

Orel, N., Lokovšek, A., Orlando-Bonaca, M., and Tinta, T. 2025. Diversity of the surface microbiome of canopy-forming brown macroalgae (Fucales) in the northern Adriatic. Microbiol. Spectr. 13, e02204–24.

Orellana, L.H., Francis, T.B., Ferraro, M., Hehemann, J.-H., Fuchs, B.M., and Amann, R.I. 2022. Verrucomicrobiota are specialist consumers of sulfated methyl pentoses during diatom blooms. ISME J. 16, 630–641.

Orellana, L.H., Krüger, K., Sidhu, C., and Amann, R. 2023. Comparing genomes recovered from time-series metagenomes using long- and short-read sequencing technologies. Microbiome 11, 105.

Palmer, J.M., and Stajich, J. 2020. Funannotate v1.8.1: Eukaryotic genome annotation.

Parks, D.H., Imelfort, M., Skennerton, C.T., Hugenholtz, P., and Tyson, G.W. 2015. CheckM: assessing the quality of microbial genomes recovered from isolates, single cells, and metagenomes. Genome Res. 25, 1043–1055.

Payne, S. 2022. Viruses: From understanding to investigation. Elsevier.

Popper, Z.A., Michel, G., Hervé, C., Domozych, D.S., Willats, W.G.T., Tuohy, M.G., Kloareg, B., and Stengel, D.B. 2011. Evolution and diversity of plant cell walls: From algae to flowering plants. Annu. Rev. Plant Biol. 62, 567–590.

Quince, C., Walker, A.W., Simpson, J.T., Loman, N.J., and Segata, N. 2017. Shotgun metagenomics, from sampling to analysis. Nat. Biotechnol. 35, 833–844.

Rodriguez-R, L.M., Gunturu, S., Tiedje, J.M., Cole, J.R., and Konstantinidis, K.T. 2018. Nonpareil 3: Fast estimation of metagenomic coverage and sequence diversity. mSystems 3, 10.1128/msystems.00039-18.

Rousseau & Demoulinger, C.& G., et al. 2025. A review on the chemical ecology of the Fucaceae holobionts: from fundamental knowledge to applications. Comptes Rendus Chim. 26, 23–47.

Rousseau, C. 2025. Ecological and functional roles of microorganisms in the brown seaweed Ascophyllum nodosum holobiont.

Rousseau, C., Henry, N., Rousvoal, S., Tanguy, G., Legeay, E., Leblanc, C., and Dittami, S.M. 2025a. A practical comparison of short- and long-read metabarcoding sequencing: Challenges and solutions for plastid read removal and microbial community exploration of seaweed samples. Mol. Ecol. Resour. 25, e14129.

Rousseau, C., Rousvoal, S., Leblanc, C., and Dittami, S.M. 2025b. Microbial DNA extraction from the brown seaweed Ascophyllum nodosum. Protocol.io.

Rousseau, C., Tanguy, G., Legeay, E., Blanquart, S., Belcour, A., Rousvoal, S., Potin, P., Leblanc, C., and Dittami, S.M. 2025c. A duo of fungi and complex and dynamic bacterial community networks contribute to shape the Ascophyllum nodosum holobiont. Environ. Microbiome 21, 11.

Saha, M. et al. 2024. Progress and future directions for seaweed holobiont research. New Phytol. 244, 364–376.

Saha, M., and Weinberger, F. 2019. Microbial “gardening” by a seaweed holobiont: Surface metabolites attract protective and deter pathogenic epibacterial settlement. J. Ecol. 107, 2255– 2265.

Seemann, T. 2014. Prokka: rapid prokaryotic genome annotation. Bioinformatics 30, 2068– 2069.

Sichert, A. et al. 2020. Verrucomicrobia use hundreds of enzymes to digest the algal polysaccharide fucoidan. Nat. Microbiol. 5, 1026–1039.

Sichert, A., Pollak, S., Priest, T., Goyal, A., Miravet-Verde, S., Sunagawa, S., Cordero, O.X., and Sauer, U. 2026. Synergistic degradation of fucoidans in the ocean. Nature 658, 682–689.

Singh, R.P., and Reddy, C.R.K. 2014. Seaweed-microbial interactions: key functions of seaweed-associated bacteria. FEMS Microbiol. Ecol. 88, 213–230.

Steinberg, P.D., and Kjelleberg, S. 2002. Chemical cues for surface colonization. J. Chem. Ecol. 17.

Turnbaugh, P.J. et al. 2009. A core gut microbiome in obese and lean twins. Nature 457, 480– 484.

Vallet, M., Strittmatter, M., Murúa, P., Lacoste, S., Dupont, J., Hubas, C., Genta-Jouve, G., Gachon, C.M.M., Kim, G.H., and Prado, S. 2018. Chemically-mediated interactions between macroalgae, their fungal endophytes, and protistan pathogens. Front. Microbiol. 9, 3161.

Wahl, M., Goecke, F., Labes, A., Dobretsov, S., and Weinberger, F. 2012. The second skin: Ecological role of epibiotic biofilms on marine Oorganisms. Front. Microbiol. 3.

Wahl, M., Shahnaz, L., Dobretsov, S., Saha, M., Symanowski, F., David, K., Lachnit, T., Vasel, M., and Weinberger, F. 2010. Ecology of antifouling resistance in the bladder wrack Fucus vesiculosus: patterns of microfouling and antimicrobial protection. Mar. Ecol. Prog. Ser. 411, 33–48.

Wang, J., He, W., Huang, X., Tian, X., Liao, S., Yang, B., Wang, F., Zhou, X., and Liu, Y. 2016. Antifungal new oxepine-containing alkaloids and xanthones from the deep-sea-derived fungus Aspergillus versicolor SCSIO 05879. J. Agric. Food Chem. 64, 2910–2916.

Warren, M.J., Raux, E., Schubert, H.L., and Escalante-Semerena, J.C. 2002. The biosynthesis of adenosylcobalamin (vitamin B_12_). Nat. Prod. Rep. 19, 390–412.

Weigel, B.L., Miranda, K.K., Fogarty, E.C., Watson, A.R., and Pfister, C.A. 2022. Functional insights into the kelp microbiome from metagenome-assembled genomes. mSystems 7, e01422–21.

Wilkie, I., Von Possel, N., Sauma-Sánchez, T., Reintjes, G., and Orellana, L.H. 2026. Conserved glycan-utilization strategies shape Akkermansiaceae success across aquatic and gut ecosystems. ISME J. 20, wrag096.

Zhang, Y.-S., Zhang, Y.-Q., Zhao, X.-M., Liu, X.-L., Qin, Q.-L., Liu, N.-H., Xu, F., Chen, X.-L., Zhang, Y.-Z., and Li, P.-Y. 2024. Metagenomic insights into the dynamic degradation of brown algal polysaccharides by kelp-associated microbiota. Appl. Environ. Microbiol. 90, e02025–23.

Zhao, J., Nair, S., Zhang, Z., Wang, Z., Jiao, N., and Zhang, Y. 2024. Macroalgal virosphere assists with host–microbiome equilibrium regulation and affects prokaryotes in surrounding marine environments. ISME J. 18, wrae083.

Zhou, Z., Tran, P.Q., Breister, A.M., Liu, Y., Kieft, K., Cowley, E.S., Karaoz, U., and Anantharaman, K. 2022. METABOLIC: high-throughput profiling of microbial genomes for functional traits, metabolism, biogeochemistry, and community-scale functional networks. Microbiome 10, 33.

